# Expanding ecDNA biology beyond cancer: ecDNA-associated micronucleation in yeast

**DOI:** 10.64898/2026.12.11.773374

**Authors:** Takahiro Asanuma, Nestor Saiz, Kaiyuan Zhu, David Duran, Mark Grivainis, Mahsa Faizrahnemoon, Tong Shu, Satoru Tsunemine, David Fenyö, Vineet Bafna, Timothee Lionnet, Liam J. Holt, Yota Murakami, Jef D. Boeke

## Abstract

Extrachromosomal DNA (ecDNA) and two closely related phenomena, formation of homogeneously staining regions (HSRs) and micronucleation, are commonly observed in aggressive cancers. However, whether these phenomena arise from cancer-specific process or have their roots in fundamental cellular mechanisms shared across eukaryotes remains unclear. Here, using the unicellular eukaryote *Schizosaccharomyces pombe*, we show that introducing a linear DNA fragment lacking sequence homology to the host genome generates ecDNA-like molecules sharing key features with ecDNA in cancer cells, including multiple copies per nucleus, stochastic inheritance, and enrichment of an active histone mark. This ecDNA exhibits a tandem-repeat structure, and long-read sequencing-based structural analysis suggests that it forms through i) NHEJ-mediated circle formation, ii) circle replication, followed by iii) homologous recombination-mediated multimerization. In addition, the same transformation yields transformants containing HSR-like structures presumably derived from ecDNA. Live-cell imaging further revealed that lagging ecDNA during mitosis leads to formation of micronuclei. These findings extend the study of ecDNA biology beyond the context of cancer.

## Introduction

Extrachromosomal DNA (ecDNA) represents a distinct mode of oncogene amplification in cancer cells. Historically referred to as double minutes (DMs), ecDNA was initially considered a rare phenomenon restricted to certain cancer types. However, recent studies have revealed that ecDNA is more widespread across diverse cancer types than previously recognized^1,2^. ecDNAs consist of extrachromosomal circular double-stranded DNA molecules lacking centromeres and telomeres and ranging in size from approximately 100 kb to several megabases^3,4^. It can comprise a single DNA fragment or multiple fragments derived from the same or different chromosomes^4–7^. Importantly, ecDNA often carries highly expressed oncogenes owing to its open chromatin structure, consistent with enrichment of active histone modifications^4^. EcDNA can be present in up to several hundred copies within a single nucleus^1^, and can form clusters known as hubs, potentially facilitating intermolecular enhancer-promoter interactions promoting oncogene overexpression^7,8^. The resulting high-level oncogene expression, driven by both increased copy number and the transcription-enhancing properties of ecDNA, may contribute to tumorigenesis and tumor progression^2,9–13^.

Another hallmark of ecDNA is its stochastic inheritance during cell division. It has been reported that ecDNA copy number varies significantly among individual cells, even of identical clonal origin^1^. ecDNA is centromereless and cannot directly attach to the mitotic spindle and instead relies on a mechanism known as mitotic hitchhiking for inheritance. During hitchhiking, ecDNA molecules attach to mitotic chromosomes and are co-inherited in daughter nuclei^14–17^. The molecular mechanism underlying mitotic hitchhiking remains incompletely understood but recent studies suggest that CpG-rich promoter-associated “retention elements,”^18^ mitotic ecDNA transcription^19^ and transcription-associated machineries can contribute to this process^20^. Unlike conventional chromosome segregation, hitchhiking does not ensure equal segregation, leading to random distribution of ecDNA between daughter cells^8,19,21^.

Micronuclei (MN) can arise from lagging chromosomes or acentric chromosomal fragments that fail to be mitotically incorporated into daughter nuclei^22^, but importantly, ecDNA too can lag behind segregating chromosomes and generate MN^19,23,24^. MN containing ecDNA can reportedly be expelled from cells^25^ and ecDNA transcription can be suppressed within MN^19,26,27^. Consistently, a higher frequency of ecDNA-containing MN in tumors has been associated with better patient survival in neuroblastoma^27^, suggesting that micronucleation may limit oncogenic potential of ecDNA. Conversely, chromothripsis of chromosomes in MN can generate ecDNA^28^, and ecDNA trapped within MN can undergo structural evolution, thereby potentially facilitating cancer cell adaptation^24^. Thus, despite extensive studies in cancer cells, the complex interplay between MN and ecDNA, as well as the biological significance of ecDNA incorporation into MN, is not yet fully understood.

In contrast to ecDNA, homogeneously staining regions (HSRs) represent an intrachromosomal form of oncogene amplification in cancer cells. Although HSRs can be identified by their characteristic homogenous staining pattern in metaphase spreads, they are proposed to arise through distinct mechanisms, including breakage-fusion-bridge (BFB) cycles and ecDNA reintegration into chromosomes^29^. HSRs arising from BFB cycles are characterized by inverted duplications resulting from repeated sister chromatid fusion and chromosome bridge breakage over multiple cell cycles. In the case of ecDNA reintegration, HSRs can arise at native or ectopic chromosomal loci as extended repetitive structures. Previous studies using short-read sequencing have provided compelling evidence that these HSRs consist of amplicons originating from ecDNA^1,24^. However, their large size and repetitive nature make complete structural reconstruction challenging, limiting our understanding of how they arise. Furthermore, HSRs have been proposed to function as a reservoir for ecDNA, as ecDNA clones can emerge from HSR clones^1,24,30^. Such plasticity, potentially driven by genomic instability in cancer cells, further complicates our understanding of the relationship between HSRs and ecDNA^24^.

Several models have been proposed to explain the initial formation of ecDNA^31^. Among them, the classical “episome” model of gene amplification offers a distinct perspective on how ecDNA might become established^32,33^. This model proposes that submicroscopic circular DNA molecules carrying drug-resistance genes or oncogenes are initially generated and subsequently undergo multimerization, eventually amplifying further giving rise to cytogenetically detectable ecDNA. These ecDNAs can subsequently integrate into chromosomes, thereby forming HSRs in a subpopulation of cells^34,35^. A previous study suggested that such ecDNA can consist of highly regular tandem arrays^36^. However, their precise structures and the mechanisms underlying such multimerization of ecDNA remain poorly understood.

In this study, we established a novel ecDNA model system using *Schizosaccharomyces pombe*, a well-established unicellular eukaryotic model organism. In this system, ecDNA is generated by transformation with linear DNA fragments encoding any of three distinct marker genes. This yeast ecDNA system recapitulates key features of ecDNA in cancer cells. Structural analysis of ecDNA revealed that almost all isolated ecDNAs comprised pure or near-pure tandem repeats of the introduced DNA fragment, with junctions consistent with non-homologous end joining (NHEJ). We developed a long-read sequencing-based pipeline QURURI to specifically analyze tandem-repeat ecDNA structures. The results from these analyses support a model in which one or more circular DNA precursors are first generated from introduced DNA fragments by NHEJ and subsequently undergo fusion-mediated multimerization. Furthermore, we also isolated transformants harboring three distinct types of HSR-like structures, presumably derived from integration of ecDNA. Live-cell imaging further revealed that ecDNA foci frequently exhibit a distinctive all-or-none segregation pattern between daughter cells and that lagging ecDNA during mitosis gave rise to cytoplasmic micronuclei, providing, to our knowledge, the first evidence of micronucleation in normal yeast cells.

## Results

### Generation of extrachromosomal circular DNA (ecDNA) in *Sch. pombe* from *ura4^+^* amplicons

To establish an ecDNA model system in yeast, we amplified a 1.8 kb fragment containing the functional *ura4^+^* gene, required for growth on medium lacking uracil, and found that it could be maintained episomally following introduction into the *ura4-D18* strain, from which the *ura4* locus was previously completely deleted^37^ (Figure 1A). The transformants were selected using a synthetic minimal medium lacking uracil (EMM–Ura), which selects for cells expressing the *ura4^+^* gene. The resultant transformants formed colonies of varying size after 5 days of incubation at 30℃ (Figure 1A). We then isolated 96 independent clones by re-streaking single colonies onto (EMM–Ura) plates. To characterize the Ura^+^ phenotype of these transformants, we examined their sensitivity to 5-fluoroorotic acid (5-FOA), which is toxic to cells expressing *ura4^+^* ^38^. Based on their FOA sensitivity, the transformants were classified into three types: 5-FOA-resistant (56/96, 58%), 5-FOA partially resistant (19/26, 20%), and 5-FOA sensitive (21/96, 22%). Notably, 5-FOA-resistant transformants obviously showed both a Ura^+^ phenotype and resistance to 5-FOA, two typically mutually exclusive phenotypes (Figure 1B). We selected three clones of each type for further analyses and quantified *ura4*^+^ copy number by qPCR, using a wild-type strain carrying a single copy of *ura4^+^* as a control. FOA-resistant clones had paradoxically high *ura4^+^* gene copy numbers, with up to 20 copies, whereas sensitive and partially resistant clones showed low copy numbers (Figure 1C).

**Figure 1.**
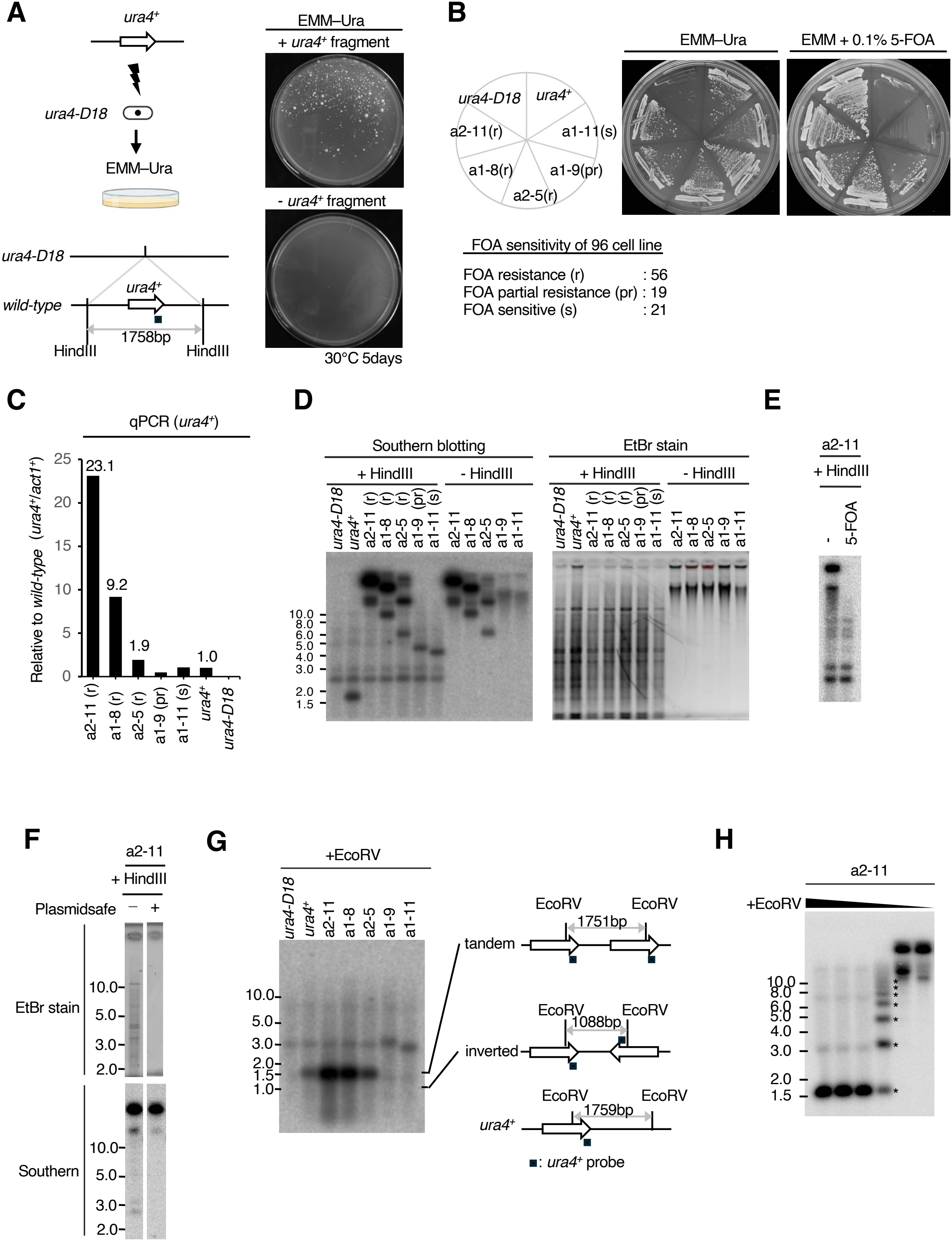
| Generation of extrachromosomal circular DNA (ecDNA) in *Sch. pombe* from *ura4^+^*amplicons. (A) Left, diagram of experimental scheme for *ura4^+^* amplicon and *ura4-D18* system. *ura4^+^* PCR amplicons were transformed into *ura4-D18* strain. Black rectangle indicates position of *ura4^+^* probe used for Southern blotting. Right, representative images of resultant colonies on EMM–Ura plates incubated at 30℃ for 5d after transformation. (B) Characterization of Ura^+^ transformants based on 5-FOA susceptibility. Distribution of three phenotypic classes, –resistant (r), partially resistant (pr), and sensitive (s); representative images are shown. (C) qPCR estimation of *ura4^+^* amplicon copy number for representative Ura^+^ transformants, normalized to endogenous *act1^+^* and presented relative to wild-type. (D) Left, Southern blot of representative Ura^+^ transformants with or without HindIII digestion. Right, agarose gel before blotting. (E) Southern blot of a2-11 before/after 5-FOA selection, following HindIII digestion. (F) Southern blotting of HindIII-digested total DNA from a2-11 with or without prior Plasmid-Safe ATP-Dependent DNase (exonuclease) treatment. Upper, ethidium bromide-stained agarose gel pre-transfer. Lower, Southern blot probed for *ura4^+^*. (G) Left, Southern blot of EcoRV-digested DNA from Ura^+^ transformants. Right, schematic showing EcoRV sites in tandem or inverted *ura4^+^* repeats and at the endogenous *ura4^+^*locus. Black rectangle indicates position of *ura4^+^* probe. (H) Southern blot of a2-11 following partial digestion with EcoRV. Partial digestion with EcoRV was performed using diluted EcoRV. Asterisks represent bands derived from *ura4^+^* tandem repeat. The Petri dish illustration was obtained from BioRender.com (full license).

To determine whether the introduced *ura4^+^* fragments were maintained episomally, we performed Southern blot analysis of HindIII digests. Because the transformed *ura4^+^* PCR products lack HindIII sites (Figure 1A), *ura4^+^* fragments integrated into genomic DNA (gDNA) were expected to produce a band whose size depended on the flanking HindIII sites in the gDNA. Indeed, transformants with few copies of *ura4^+^* (a1-9, a1-11) produced a single band in Southern blot analysis with varied band sizes between clones (Figure 1D), suggesting that *ura4^+^* was randomly integrated into gDNA in these clones. In contrast, all transformants with high *ura4^+^* gene copy number (a2-11, a1-8, a2-5) and a FOA-resistant phenotype showed distinctive two-band patterns (Figure 1D). Undigested gDNA samples were analyzed in parallel, and integrant clones showed bands at a molecular weight much greater than 10 kb (Figure 1D, EtBr stain, –HindIII a1-9, a1-11), corresponding to unresolved high-molecular-weight gDNA. In contrast, gDNA from high-copy-number clones showed the same distinctive two-band pattern with or without HindIII digestion (Figure 1D, Southern, –HindIII, a2-11, a1-8, and a2-5), indicating that the introduced *ura4^+^* genes in these clones were not integrated into gDNA but instead maintained as extrachromosomal DNA.

The extrachromosomal nature of these DNA elements explains the counterintuitive dual Ura^+^ and 5-FOA^R^ phenotype, as cells that lose extrachromosomal *ura4^+^* elements can survive 5-FOA selection. Consistent with this, following selection on 5-FOA, the resulting derivative lost its Ura^+^ phenotype, and the distinctive *ura4^+^* bands disappeared. (Figure 1E).

To directly test the circularity of the extrachromosomal *ura4*^+^ genes, we used Plasmid-Safe ATP-dependent DNase, which degrades linear dsDNA and linear ssDNA as well as closed circular ssDNA, but not closed circular dsDNA. Whole extracted gDNAs including the extrachromosomal *ura4^+^* were digested with HindIII for fragmentation and then by Plasmid-Safe DNase. Linear DNA fragments generated by HindIII digestion of gDNA, which appeared as a ladder upon EtBr staining, were completely degraded by Plasmid-Safe DNase treatment (Figure 1F, EtBr). By contrast, *ura4^+^* signals derived from the extrachromosomal element were resistant to Plasmid-Safe DNase treatment (Figure 1F, Southern).

Importantly, the sizes of these extrachromosomal elements varied among transformants (Figure 1D) and correlated with the *ura4^+^* copy number measured by qPCR (Figure 1C), suggesting that they consisted of multiple concatenated *ura4^+^* fragments rather than single-copy circular molecules expected from previous studies^37^. To determine their structure, we next performed Southern blotting with EcoRV digestion, which can distinguish between tandem and inverted repeats of *ura4^+^* fragment (Figure 1G, right). This revealed that all three extrachromosomal *ura4^+^* circular elements consisted of tandemly repeated *ura4^+^* fragments (Figure 1G, left). The absence of additional bands apart from the expected band suggested that these extrachromosomal elements consisted solely of *ura4^+^*, without large additional insertions. Further, partial digestion by EcoRV revealed that one representative clone, a2-11, contained at least seven copies of *ura4^+^* fragments (Figure 1H). Taken together, these results indicated that introducing *ura4^+^* fragments into cells lacking a homologous genomic sequence generates an extrachromosomal element consisting of tandemly repeated *ura4^+^*. Notably, we found that similar extrachromosomal elements molecules could also be generated from amplicon carrying other selectable marker genes using the same transformation strategy (Figure S1), indicating that this phenomenon is not specific to the *ura4^+^* amplicon but is generalizable. We refer to these elements as extrachromosomal DNA (ecDNA) because (i) they are circular and extrachromosomal and (ii) they share important characteristics with ecDNA found in cancer cells, as described below.

### ecDNA in *Sch. pombe* exists as multiple intranuclear DNA molecules that are stochastically inherited

To analyze the behavior of yeast ecDNAs, we next performed FISH analysis using a *ura4^+^* probe with the representative ecDNA strain, a2-11. Unexpectedly, we found that 5–10 foci were present within individual nuclei, suggesting that multiple ecDNA molecules can coexist within a single nucleus (Figure 2A). There were also cells lacking foci (Figure 2A, arrowhead) in cells grown in selective medium. Consistent with this, representative FISH images of anaphase cells suggested that these foci appeared to segregate unequally into only one daughter cell in some mitotic cells (Figure 2B), and some foci appear to be left behind after chromosomal DNA segregation.

**Figure 2.**
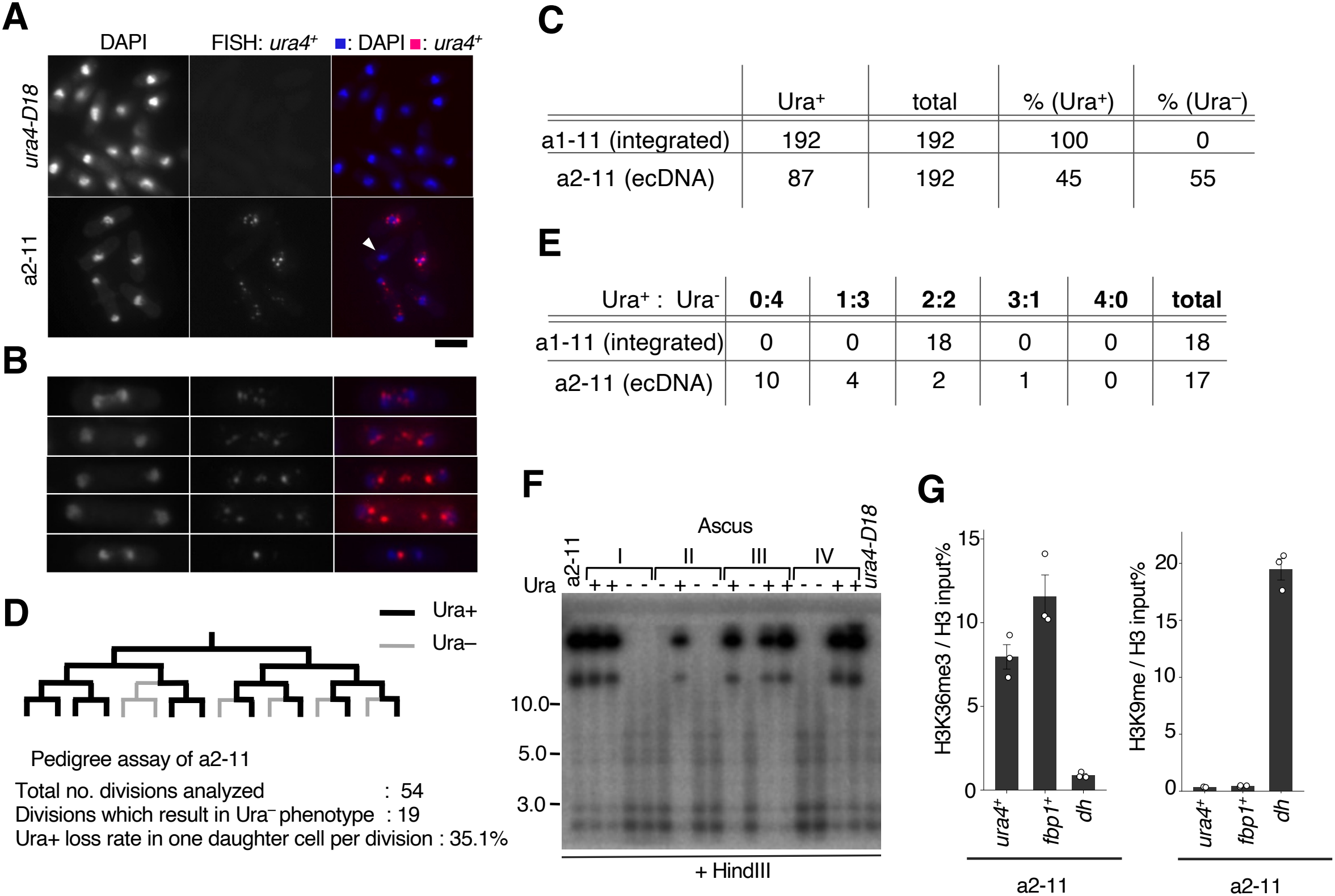
| Multiple ecDNA molecules, segregating stochastically mitotically and meiotically, characterized by active histone mark. (A) FISH analysis of parental *ura4-D18* and *ura4^+^* ecDNA strains, a2-11. Signals from the *ura4^+^*probe is shown in magenta; DNA stained by DAPI (4’, 6’-diamidino-2-phenylindole) in blue. Scale bar, 5 μm. (B) Representative FISH images of anaphase cells. Some *ura4^+^* foci appeared to lag behind segregating chromosomes. Bottom, representative image of segregation of *ura4^+^* ecDNA into only one daughter nucleus. (C) Fraction of Ura+ cell in the indicated strains under selective condition, determined by replica-plating. (D) Mitotic stability of *ura4^+^*ecDNA was evaluated by pedigree analysis. Top, representative pedigree of a2-11. After each mitotic division, daughter cells were separated using a micromanipulator, and Ura^+^ cell lineages were reconstructed from the resulting colonies. Bold lines indicate Ura^+^ lineage. Bottom, summary of 54 mitotic divisions. (E) Meiotic inheritance of *ura4^+^*ecDNA. Indicated strains were crossed with parental *ura4-D18* strain, and segregation of Ura^+^ phenotype was evaluated. (F) Southern blot of HindIII-digested DNA from progeny of crosses in (E). Square brackets group four spore-derived ascus progeny. Ura± denotes either Ura^+^ and Ura^−^ phenotype. Parental strain a2-11 before meiosis is included as a control. (G) ChIP-qPCR analysis of H3K36me3 (left) and H3K9me (right) with *ura4^+^* ecDNA strain a2-11. The euchromatic *fbp1^+^* locus and pericentromeric *dh* repeat served as controls for H3K36me3 and H3K9me, respectively. H3K36me3 and H3K9me ChIP signals were calculated as percent input and normalized to H3 ChIP signals. Error bars represent SEM; n = 3 biological replicates.

To investigate ecDNA inheritance during propagation, we evaluated the fraction of cells harboring ecDNA under selective conditions. Cells carrying *ura4^+^* ecDNA were grown in selective EMM–Ura liquid medium and then plated on nonselective medium supplemented with uracil. The resulting colonies were replica-plated onto EMM–Ura to determine the proportion retaining the Ura^+^ phenotype. Clone a1-11, carrying a single genomically integrated copy of *ura4^+^* (Figure 1D), showed complete retention of the Ura^+^ phenotype as expected. In contrast, only 45.3% of colonies derived from the representative ecDNA clone a2-11 retained the Ura^+^ phenotype (Figure 2C), suggesting that ecDNA is frequently lost even under selection.

To examine the loss rate of the Ura^+^ phenotype per cell division, we performed a pedigree assay in which each daughter cell was isolated following division, and phenotypes of resulting colonies was evaluated. This experiment was performed under nonselective conditions because under selective conditions, it would be difficult to distinguish whether failure to form a Ura^+^ colony resulted from the loss of *ura4^+^* ecDNA or from cell death following manipulation. Representative results of pedigree analysis with a2-11 showed that the loss rate in one of the two daughter cells after division was 35.1% (Figure 2D).

We next examined meiotic transmission of the *ura4^+^* ecDNA. For this purpose, we crossed *ura4^+^* ecDNA strain a2-11 with a parental strain *ura4-D18* with the opposite mating type. After tetrad dissection, the phenotypes of progeny were evaluated after colony formation on non-selective medium: therefore, the calculated loss rate may be overestimated. As expected, all tetrads with a1-11, which carries a single *ura4^+^* gene integrated into the genome, showed 2:2 meiotic segregation for the Ura^+^ phenotype (Figure 2E). By contrast, tetrads with *ura4^+^* ecDNA strain a2-11 cells showed irregular segregation of Ura^+^ progeny (Figure 2E). Ten tetrads out of 17 did not produce Ura^+^ spores, indicating that the *ura4^+^* array is easily lost meiotically. 7 of 17 tetrads produced Ura^+^ spores with diverse patterns of meiotic segregation, namely, 1:3, 2:2, as well as 3:1. Thus, these results demonstrated that *ura4^+^* ecDNA can be stochastically inherited meiotically. Indeed, Southern blotting analysis of these progenies demonstrated that *ura4^+^* ecDNA were inherited episomally through meiosis (Figure 2F).

Thus, these results indicated that *ura4^+^* ecDNA exists as multiple DNA molecules in nuclei of a subpopulation of cells and that these ecDNA molecules are stochastically inherited mitotically by daughter cells, reminiscent of ecDNA inheritance in cancer cells.

### ecDNA in *Sch. pombe* is enriched for an active histone modification

Previous studies of ecDNA in cancer have reported an open and active chromatin state that facilitates high oncogene expression^4^, although the repressive histone mark H3K9me3 can be also detected on ecDNA^4,39,40^. To examine chromatin status of *ura4^+^* ecDNA, we next performed chromatin immunoprecipitation analysis followed by quantitative PCR (ChIP-qPCR). ChIP analysis using an antibody recognizing H3K9me mono-, di-, and trimethylation (H3K9me) revealed no detectable H3K9me enrichment on the *ura4^+^* ecDNA in a2-11. The level of H3K9me on the *ura4^+^* ecDNA was comparable to that on the euchromatic *fbp1^+^* gene, suggesting that heterochromatin is not formed on *ura4^+^* ecDNA, although we cannot rule out the possibility that H3K9me may be present at levels below the detection limit of our ChIP-qPCR assay. Instead, high levels of H3K36me3, a histone modification associated with transcriptional activity, were detected on *ura4^+^* ecDNA, consistent with its Ura^+^ phenotype (Figure 2G). These results indicated that *ura4^+^* ecDNA was mainly characterized by an active chromatin state, similar to ecDNA in cancer cells.

### Junction sequences between ecDNA tandem repeats are consistent with NHEJ

To gain insight into how this ecDNA is generated, we isolated 21 additional transformants harboring *ura4^+^* ecDNA and analyzed their structures. Notably, 19 of 21 ecDNAs consisted of simple tandem repeats, similar to those in the three transformants described above, whereas the remaining two contained additional complex structures, including inverted repeats in one of them (Figure S2A). Thus, *ura4^+^* ecDNA preferentially forms tandem-repeat structures.

To explore how these tandem-repeat structures formed, we analyzed junction sequences using inverse PCR (iPCR). We excluded the two structurally complex transformants, and obtained iPCR product from the remaining 19, together with the three original transformants (22 in total). Sanger sequencing revealed that 10 of 22 iPCR products were unreadable due to the overlapping junctional sequence signals, whereas the remaining 12 yielded readable sequences that could be categorized into three junction types (Figure 3A and S2B); (i), three clones showed clean end-to-end-ligation of the introduced fragment; (ii), five clones had deletions of 2–11 bp from one or both ends of *ura4^+^* fragment; and (iii) four clones had deletion of 3–16 bp from both ends, with 2-bp microhomologies at junction. These junction signatures are consistent with non-homologous end-joining (NHEJ), as reported in previous studies^37,41^. However, the fact that these iPCR products were derived from tandemly-repeated ecDNA suggest that, in these readable clones, the junction sequence newly generated through error-prone NHEJ was present at all junctions of corresponding ecDNA molecules. Thus, these results suggest that tandem-repeats structures in these readable ecDNAs arise through multimerization of a circular ecDNA precursor formed by a single NHEJ-mediated ligation event, rather than through repeated independent ligation of the introduced fragments.

**Figure 3.**
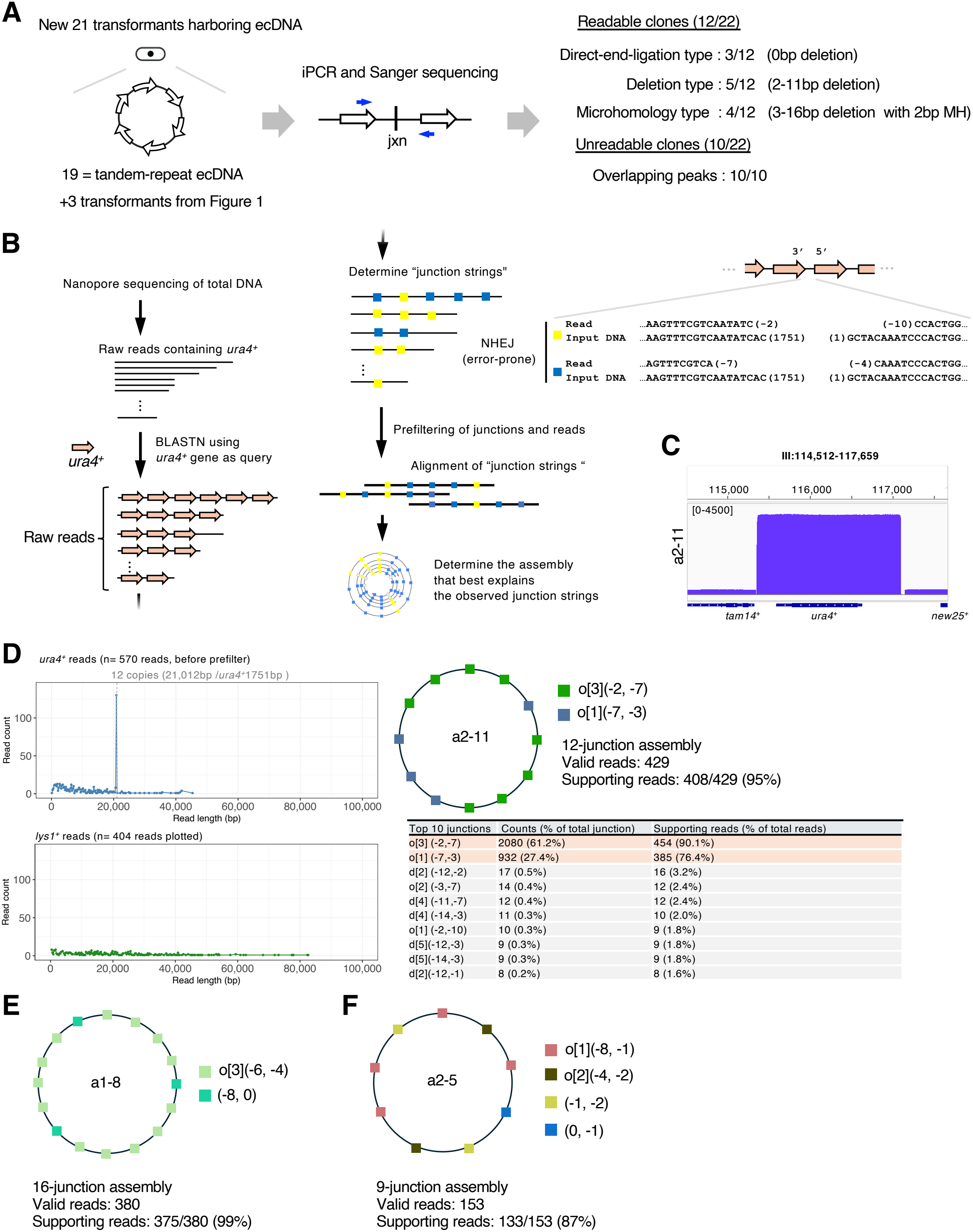
| QURURI: a nanopore sequencing-based pipeline for reconstructing tandem ecDNA structures. (A) Summary of Sanger sequencing results for inverse PCR (iPCR) spanning junctions (jxn) of *ura4^+^* tandem repeats. iPCR products from 19 additional transformants harboring tandem-repeat ecDNA and three transformants shown in Figure 1 were sequenced. Readable sequences were classified into three junction types, all consistent with NHEJ-mediated ligation. (B) Schematic of junction-based ecDNA reconstruction pipeline. Nanopore reads from total DNA were subjected to BLASTN using the introduced *ura4^+^* fragment as the query. The reads were converted into “junction strings” based on consecutive BLASTN hits, representing the order of distinct junctions consistent with error-prone NHEJ mediated ligation. The ecDNA structure that best explained the observed junction patterns was then reconstructed. See also Experimental Procedures. (C) Representative IGV view of nanopore reads from *ura4^+^* ecDNA strain a2-11. (D) Left, read-length distribution of ecDNA-derived *ura4^+^* and chromosomal *lys1^+^* reads. Gray dashed lines indicate the expected size of a 12-copy tandem array of the *ura4^+^*amplicon. Read lengths were grouped into 250-bp bins and plotted at bin midpoints. Right, best assembly of a2-11 ecDNA at a copy number of 12, revealing a dual-junction-type structure. Each colored square represents a distinct junction. Annotations indicate the number of valid reads used for reconstruction, and the junction count in the best assembly, and the number of reads supporting the reconstructed structure. Table lists top 10 detected junctions, their relative frequencies among all detected junctions and percentages of read supporting each after outlier removal (95^th^-percentile filtering). Effective junctions (supported by >50% of total reads) are highlighted in pink background (see also Fig. S3). (E) Reconstructed a1-8 ecDNA structure, dual-junction-type. (F) Reconstructed a2-5 ecDNA, quadruple-junction-type. In the junction notation, the prefix “o” denotes an overlap between the 3′ end of one BLASTN hit and the 5′ end of the next, whereas “d” denotes disjoint BLASTN hits. The number in square brackets specifies the overlap or gap length (bp). The first and second numbers in parentheses indicate the numbers of base pairs deleted from the 3′ end of the preceding hit and the 5′ end of the subsequent hit, respectively. No prefix indicates adjacent hits with neither overlap nor gap.

### Fusion of precursor ecDNAs give rise to mature ecDNAs

To gain insight into the mechanism underlying multimerization of a precursor ecDNA molecule, we next sought to resolve the structure of ecDNA in “unreadable” clones, expected to contain multiple distinct junction sequences. For this purpose, we developed a nanopore sequencing-based pipeline termed “QURURI” (Figure 3B). In this pipeline, nanopore sequencing raw reads were subjected to BLASTN analysis in which the introduced *ura4^+^* fragment was used as the query. The reads were then converted into “junction strings” based on consecutive BLASTN hits; each junction was defined by the deletion patterns at the 3’ end of one hit and the 5’ end of the subsequent hit, which arose through error-prone NHEJ. After filtering out irregular reads and defining effective junctions using a threshold to remove background junctions primarily derived from sequencing errors, the pipeline reconstructed the ecDNA structure that best explained the observed junction strings (Figure 3B and C). Using the above single-junction-type ecDNA as a control, we set the threshold such that effective junctions should be supported by >50% of total reads (Figure S3A–E). We also noticed that *ura4^+^* containing reads exhibited a distinctive read-length distribution, which was not observed in control chromosomal *lys1^+^* containing reads: a prominent peak at a length consistent with an integral multiple of the monomeric precursor length, together with a small number of longer outliers (Figure 3D, left). Because the sequencing library was prepared by transposase-mediated random adaptor insertion, the major peak in the length distribution of *ura4^+^* reads likely reflects the size of the predominant ecDNA species in the population. Tests of model plasmid preparations from bacteria and yeast transformed with the same plasmid confirmed this conclusion (Figure S3F) and similar *ura4* read-length distributions were observed in other single-junction-type ecDNAs (Figure S4). To determine the predominant ecDNA structure, we applied a 95th-percentile read-length filter to minimize the influence of rare long-read outliers.

We then analyzed a representative Sanger sequencing “unreadable” clone, a2-11. The pipeline revealed that it is a dual-junction ecDNA comprising twelve *ura4^+^* copies and twelve repeat junctions (Figure 3D, right). We also analyzed additional representative “unreadable” clones, a1-8 and a4-3, and they mainly harbored distinct dual-junction-type ecDNAs comprising 11 and 16 repeat junctions in a1-8 and 11 repeat junctions in a4-3 (Figure 3E and S5A). The junctional distribution pattern was different among these three dual-junction-type ecDNAs. Furthermore, we also identified one quadruple-junction-type ecDNA in a2-5, consisting of a 9-junction assembly comprising 4 distinct junction types (Figure 3F and S5B). As is the case with dual-junction-type ecDNA, the four distinct junction sequences were not arranged in a regular repeating pattern, implying that these multi-junction-type ecDNAs were unlikely to have been generated by simple rolling-circle amplification (RCA), which would be expected to produce a periodically repeated junction-sequence pattern. Instead, the repeated occurrence of identical junction sequences within these multi-junction-type ecDNAs supports a model in which multiple single-copy *ura4^+^* ecDNA precursors are independently generated through NHEJ at an early stage following transformation and, after limited amplification, fuse via their homologous sequences to form a mature multi-junction-type ecDNA molecule. Although we cannot exclude the possibility of RCA involvement, single-junction-type ecDNA may also arise through the same process, starting from a single precursor ecDNA molecule (Figure 4).

**Figure 4.**
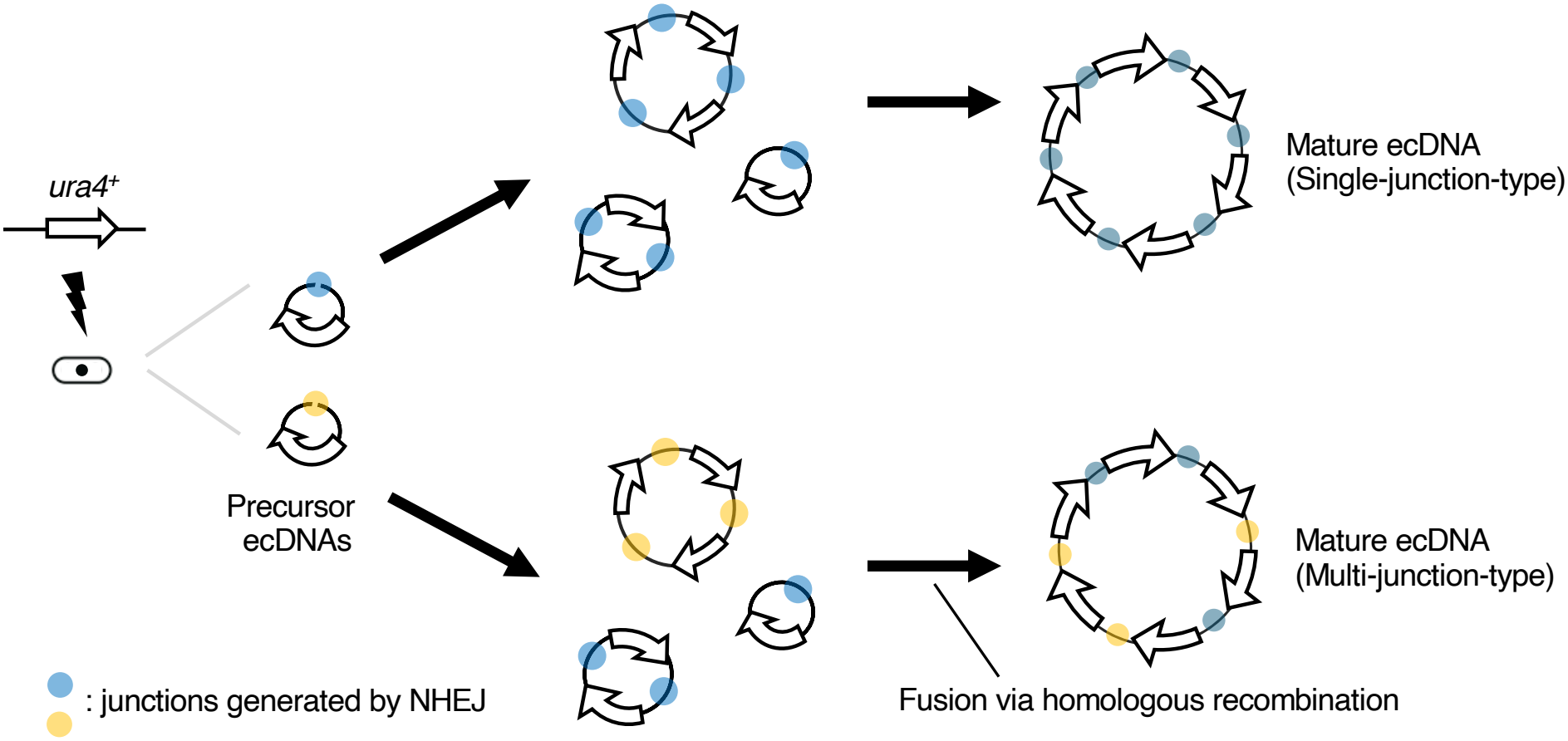
| Model for tandem-repeat ecDNA formation. Following transformation, one or a few introduced amplicons are circularized through NHEJ to generate precursor ecDNA molecules. After limited rounds of replication, these precursors or intermediates derived from them fuse to generate mature tandem-repeat ecDNA. Single- and multi-junction-type ecDNA are proposed to arise from one versus multiple precursors, respectively. Note that homologous recombination between identical circular DNA molecules could generate tandem multimers of the original sequence.

### EcDNA foci tend to co-segregate rather than segregate independently

Based on the model described above, we next established a *lacI-lacO*-based live-cell imaging system to monitor yeast ecDNA dynamics. To this end, we used an “inside-out” *ura4*^+^ construct incapable of producing a functional gene product unless joined end-to-end, containing *lacO* array in the middle of the fragment (Figure 5A). There are two advantages to using this inside-out amplicon. First, the 8-mer *lacO* array is immune to random deletion during NHEJ-mediated ligation. Second, to produce Ura^+^ transformants, the introduced fragment must undergo precise circularization or multimerization. We transformed the inside-out amplicon into a *ura4-D18* strain carrying a chromosomally integrated GFP-*lacI*-NLS expression cassette under the control of a thiamine-repressible promoter (Figure 5A). The resulting transformants were classified into two groups based on their GFP signal patterns: ecDNA-type and HSR-type (Figure 5B). In the ecDNA-type transformants, multiple nuclear foci were observed in a subpopulation of cells, whereas the HSR-type transformants showed one or two nuclear GFP foci in nearly all cells (Figures 5C and 5D). We next combined this *lacI-lacO*-based live-cell imaging system with mRFP-tagged histone H3 (Hht1) and established an automated image-analysis pipeline (Figure S6). Analysis of a representative ecDNA-type strain showed that approximately 25% of cells harbored nuclear GFP foci under selective conditions (EMM–Ura) and that, among these GFP positive cells, up to 11 GFP foci were present within a single nucleus (Figures 5C and 5D). These values are consistent with those obtained from the Ura^+^ phenotype-based mitotic stability assay (Figure 2C) and FISH analysis of the *ura4^+^* ecDNA strain (Figure 2A).

**Figure 5.**
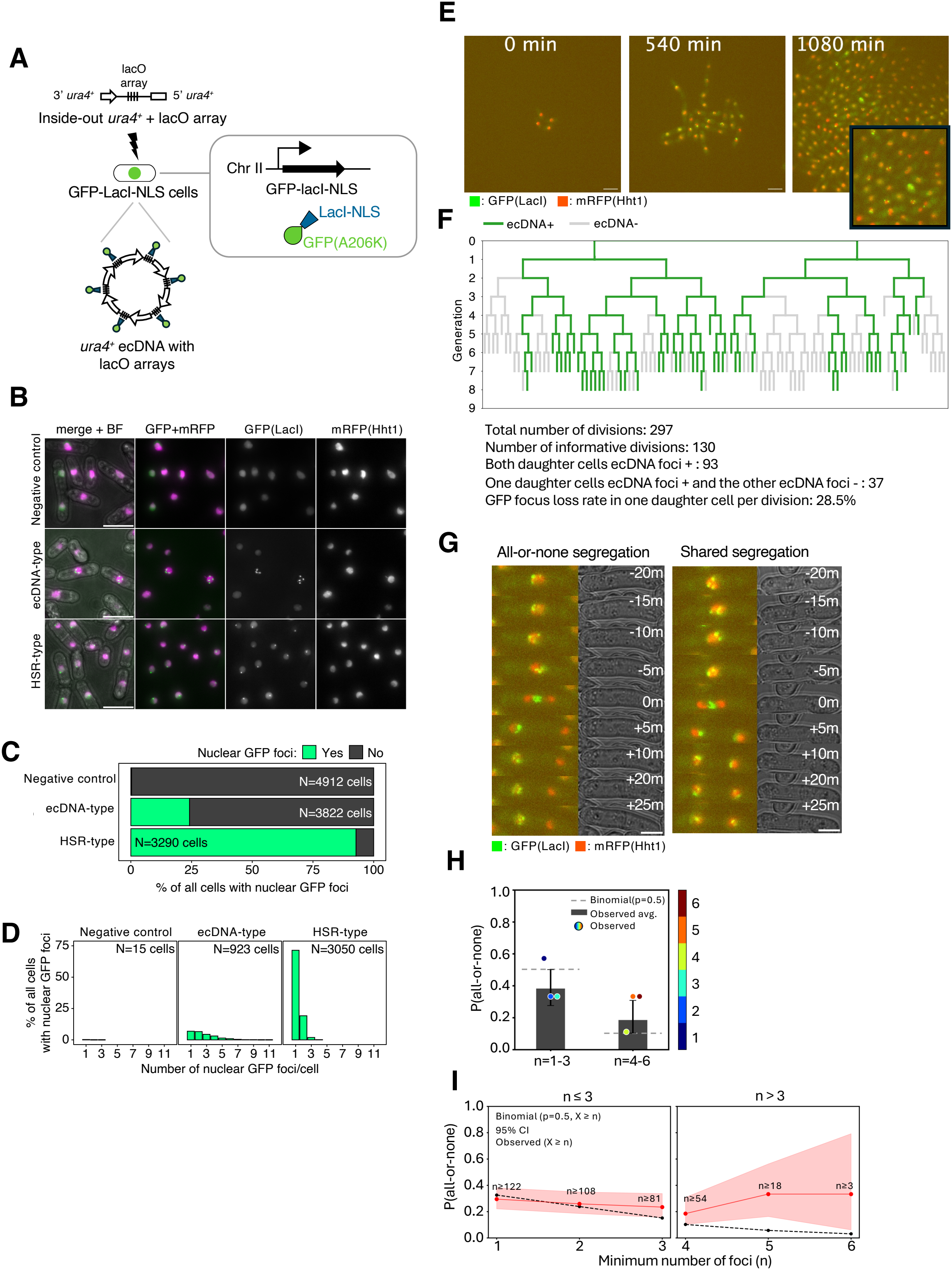
| Live-cell and time-lapse imaging of ecDNA in fission yeast using *lacI-lacO* system. (A) Schematic of strategy for live-cell ecDNA imaging. “Inside-out” *ura4^+^*PCR amplicons containing centrally located lacO array were introduced into cells expressing GFP-LacI-NLS. Inside-out design enables efficient isolation of transformants in which introduced fragment undergoes ligation and subsequent multimerization. (B) Representative images of GFP-LacI-NLS (ecDNA containing *lacO*) and Hht1-mRFP (histone H3) in an untransformed negative control, an ecDNA- and a HSR-type transformant. ecDNA-type transformants were identified by multiple GFP foci in subset of cells, whereas HSR-type transformants showed one or two foci in most cells. See also (C) and (D). Scale bar, 10 μm. (C) Stacked bar plot showing the fraction of cells with nuclear GFP foci in each strain shown in (B). (D) Histograms showing distribution of nuclear foci per cell. Cells with foci are shown; percentages are relative to all cells. (E) Representative time-lapse montage of ecDNA-type strain. See also Video S1. (F) Pedigree analysis of ecDNA segregation during cell division using time-lapse imaging. Representative pedigree of two cell lineages tracked for approximately 1,200 min are shown. Vertical line represents generation. Green and light gray lines indicate ecDNA-positive and -negative states, respectively. ecDNA loss in one daughter cell occurred in 28.5% of informative divisions (37/130). (G) Representative time-lapse montages showing all-or-none (left) and shared (right) ecDNA segregation between daughter cells. Time points are indicated in minutes (m) relative to the onset of chromosome segregation (0 min). Scale bar, 5 μm. (H) Observed probability of all-or-none ecDNA segregation compared with expectation under independent binomial segregation. Colored dots represent observed probability of all-or-none segregation among divisions with at least *n* ecDNA foci. Dark gray bars denote mean observed probability across thresholds, with error bars indicating standard error. Gray dashed lines represent theoretical probabilities expected under independent binomial segregation for the corresponding minimum foci thresholds. (I) Expanded analysis of (H) showing all-or-none segregation probability as a function of minimum number of ecDNA foci (*n*). Red points indicate observed probability at each, with red shaded region indicating 95% confidence interval estimated by 1,000 bootstrap resamples. Dashed line represents theoretical probabilities under independent binomial segregation at corresponding thresholds

We next combined this system with a microfluidic device to perform time-lapse live-cell imaging that enables tracking of ecDNA inheritance across successive cell divisions. Time-lapse imaging was performed for 20 h (approximately 6 generations) under selective conditions (Figure 5E; Video S1). Live cell imaging of ecDNA shows that unlike bulk nuclear chromatin (red histone imaging), the ecDNA signal appears to “float” as a cluster on the nuclear surface (Figure 5G), as is particularly obvious in fluorescence video photography (Video S1). This behavior is strikingly similar to that of ecDNA in certain cancer cell lines which form “hub” like structures near the nuclear periphery^40,42,43^. Furthermore, this analysis revealed that, among 130 mitotic divisions of focus-positive cells, GFP foci were lost from one of the two daughter cells in 37 divisions (28.5%) (Figure 5F). This value was consistent with that estimated from our pedigree analysis based on Ura^+^ phenotype using the *ura4^+^* ecDNA strain (Figure 2D), supporting the idea that GFP foci visualized using the *lacI–lacO* system represent *ura4^+^* ecDNA behavior and that GFP-negative cells represent loss of ecDNA during cell division. In no case were both daughter cells seen to lose foci. However, seemingly inconsistent with this interpretation, GFP focus-negative cells continued to divide for up to 5 generations under selection after losing foci. Importantly, foci never reappeared in these cells (Figure 5F). A possible explanation is that accumulated *ura4^+^* gene products expressed from ecDNA are inherited by daughter cells, allowing them to continue dividing for several generations even after loss of ecDNA.

Notably, during these observations, we found that all-or-none segregation, in which all ecDNA foci were inherited by only one of two daughters, frequently occurred even when multiple ecDNA foci were present before cell division (Figure 5G). To test whether ecDNA segregation was stochastic, we compared the observed frequency of all-or-none segregation with predictions from a binomial segregation model in which each ecDNA focus segregates independently to either daughter cell with equal probability (Figures 5H and 5I). At lower focus-number thresholds (n ≥ 1– 3), the observed frequencies were relatively close to the theoretical expectations (Figures 5H and 5I). In contrast, at higher thresholds (n ≥4– 6), the observed frequency was higher than the theoretical expectations (Figure 5H). The deviation from the theoretical expectations becomes progressively larger with increasing ecDNA focus number (Figure 5I), suggesting that ecDNA foci tend to co-segregate during cell division rather than segregate independently during mitosis.

### Three distinct types of HSR-like structures

In contrast to ecDNA-type strain, the analysis of a representative HSR-type transformant showed that nuclear foci were detected in approximately 90% of cells, most of which contained one or two foci in a single nucleus (Figure 5D). The presence of one or two nuclear GFP foci in nearly all cells of HSR-type strains suggests that the introduced amplicon containing the *lacO* array was integrated in at least two tandem copies at a single genomic locus. To confirm this, we performed nanopore sequencing of these HSR-type strains and analyzed the genomic structures formed by the introduced fragment. We analyzed 11 HSR-type strains, in all of which the introduced fragment formed repetitive structures integrated into distinct genomic loci. These structures were classified into three subtypes: tandem repeats, complex-rearrangements, and opposing-tandem (Figure 6). Among the 11 HSR-type strains, 5 were classified as tandem-repeat subtype strains, each of which contained a simple tandem repeat structure composed of 2–10 copies of the introduced fragment formed (Figure 6A and S7A). 4 of 11 HSR-type strains contained complex rearranged structures comprising tandemly repeated, inverted and fragmented copies of the introduced fragment (Figure 6B and S7B). Finally, the remaining 2 of 11 HSR-type strains contained an inverted pair of tandem-repeat structures, in which tandem amplicon repeats switched orientation approximately midway through the structure (Figure 6C and S7C). The inverted structure in one of these strains consisted of >45 copies of the introduced fragment (Figure 6C).

**Figure 6.**
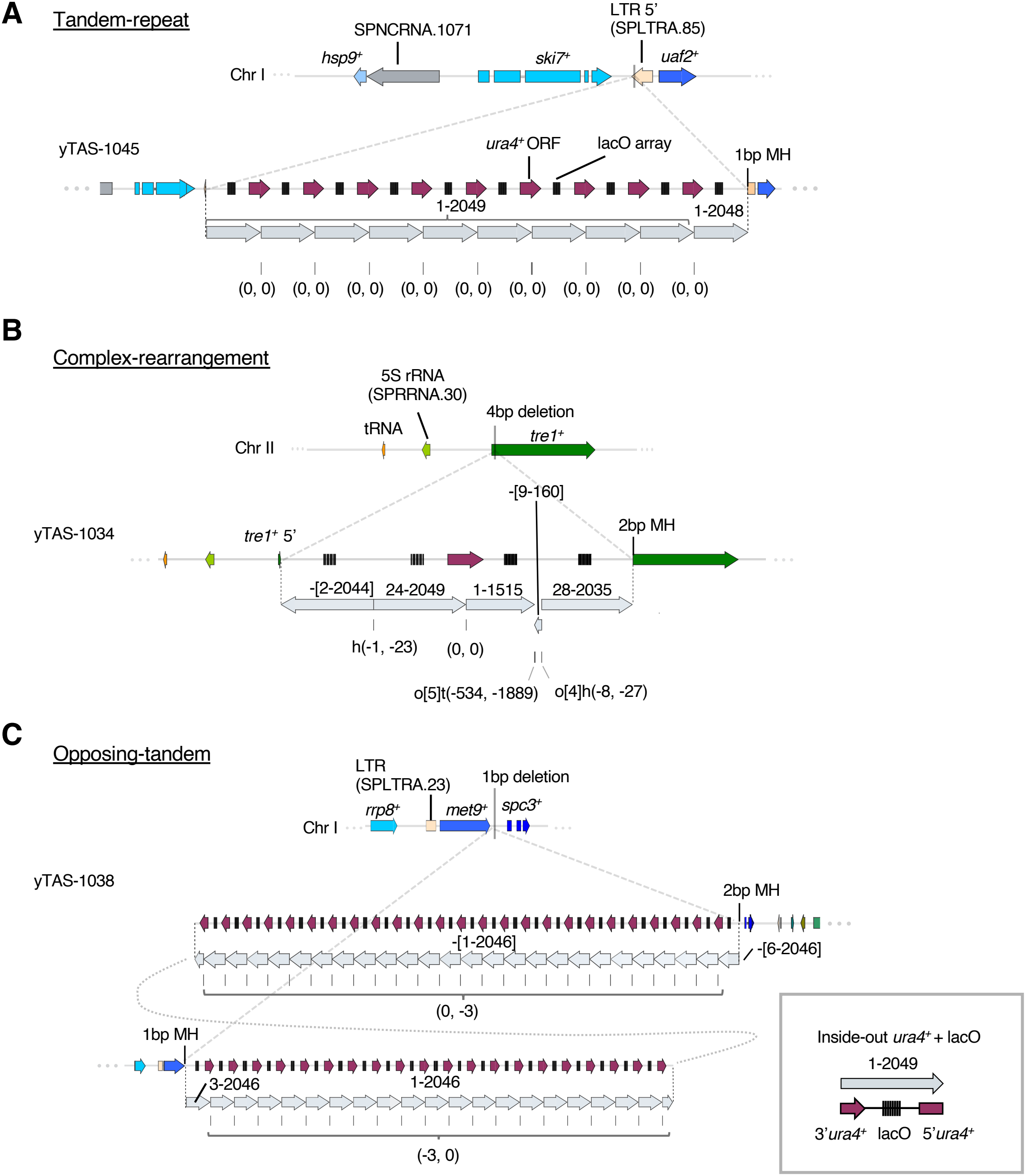
| Three distinct HSR-like structural subtypes. Representative structures from HSR-type transformants: (A) tandem-repeat, (B) complex-rearrangement, and (C) opposing-tandem. Purple arrows indicate potentially functional *ura4^+^*ORFs with intact reading frames; clusters of vertical lines indicate 8-mer lacO arrays. Inset shows introduced amplicon, an inside-out *ura4^+^*gene containing 8-mer lacO arrays. Light gray arrows below each structures represent the introduced amplicon, with numbers above indicating coordinates in the original sequence. Minus-strand coordinates in square brackets have a minus sign prefix. At junctions, number in parentheses indicate base pairs deleted from amplicon ends. Prefix “o” denotes overlapping adjacent amplicons with overlap lengths shown in square brackets. Prefix “t” and “h” before parentheses indicate tail-to-tail and head-to-head junctions, respectively. Where applicable, base pairs lost during integration and presence and length of microhomology (MH) are indicated at integration site (see also Experimental Procedures).

The integration sites in these strains represented random distinct genomic loci. Importantly, except for one tandem-repeat subtype strain that showed a 2,638-bp local duplication at the integration site (Figure S7A), no substantial rearrangements were observed in the genomic regions flanking the integration sites in any of these three subtypes, even in the complex-rearrangement and opposing-tandem subtypes, despite their complex and large structures. These observations suggest that these structures were generated extrachromosomally and subsequently integrated into gDNA.

Intriguingly, junctional sequence analysis of opposing-tandem subtype revealed that all repeat junctions in both opposing arrays, each comprising >20 copies of the introduced amplicon, shared the same junctional sequences, indicating a common origin (Figure 6C). Similarly, the largest structure of the tandem-repeat subtype, comprising 10 copies of the introduced fragment, also shared identical junction sequences (end-to-end-ligation) (Figure 6A). These results suggest that the tandem repeats in both structures arose through multimerization of their respective precursors, containing a single junction sequence, as observed for single-junction-type ecDNA. On the other hand, junction sequence analysis of complex-rearrangement subtype strains identified frequent short overlaps, particularly those involving fragmented copies (15/49 junctions versus 0/18 in the tandem-repeat subtype and 2/56 in the opposing-tandem subtype; Figure 6 and S7). Overlaps ranged from 1 to 108 bp, suggesting that microhomology-mediated rearrangement may contribute to its formation.

### Lagging ecDNA during mitosis leads to micronucleation in yeast

Previous studies have shown that ecDNA-containing micronuclei are present in cancer cells and that ecDNA detached from mitotic chromosome can be incorporated into micronuclei following mitosis^19,23,24^. Strikingly, during imaging of yeast ecDNA, we found that a small subset of cells exhibited GFP foci in their cytoplasm (Figure 7A). Importantly, these cytoplasmic GFP foci colocalized with H3-mRFP, suggesting that these structures contain chromatinized DNA (Figure 7A). Because we realized that GFP signals occasionally disappeared while H3-mRFP foci persisted (data not shown), we quantified the frequency of cytoplasmic H3-mRFP foci in ecDNA strain. This revealed that approximately 1% of cells in a representative ecDNA-type strain exhibited these cytoplasmic foci, whereas they were rarely observed in the parental strain lacking ecDNA or a representative HSR-type strain (Figure 7B). Furthermore, live-cell imaging demonstrated that these cytoplasmic foci arose from lagging ecDNA during mitosis (Figure 7C; Video S2), suggesting micronucleation in yeast, reminiscent of ecDNA-associated micronuclei in cancer cells. Thus, our findings reveal that ecDNA-associated micronucleation is not restricted to cancer cells but also occurs in yeast.

**Figure 7.**
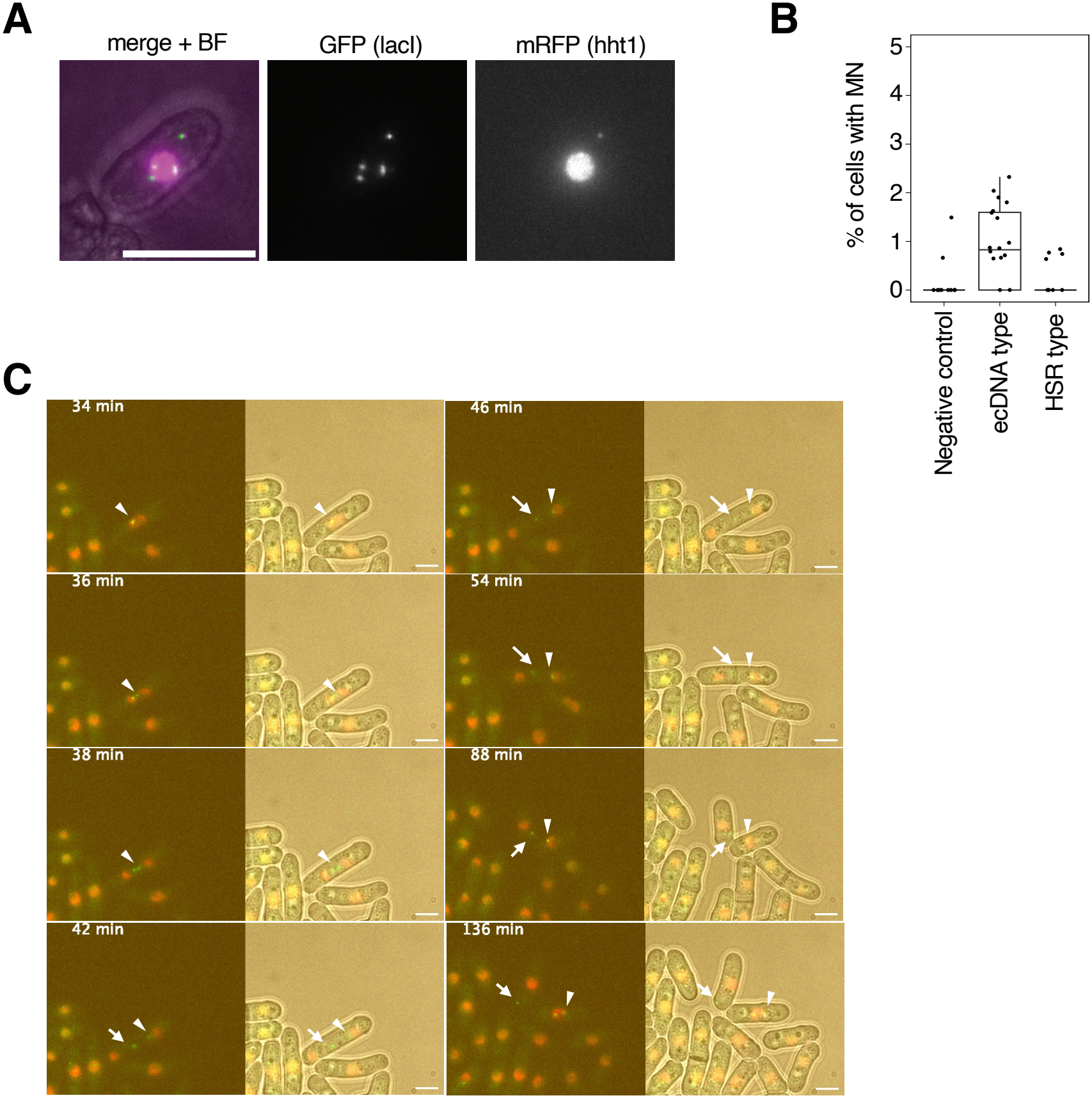
| Lagging ecDNA during mitosis leads to micronuclei in fission yeast. (A) Representative image showing nuclear GFP-LacI-NLS foci and a cytosolic focus positive for both GFP and mRFP. Scale bar, 10 μm. (B) Box plots showing fraction of all cells with cytoplasmic mRFP foci with indicated strains. (C) Representative time-lapse montages showing lagging ecDNA followed by micronuclei. The arrowhead marks ecDNA; the arrow indicates lagging ecDNA and resultant micronucleus structure. Scale bar, 5 μm. See also Video S2.

## Discussion

### Yeast ecDNA recapitulates key features of cancer ecDNA

In this study, we demonstrate that introducing a genetically selectable amplicon can lead to the formation of ecDNA consisting of tandemly repeated sequences in *Sch. pombe*. This ecDNA shares key features with ecDNAs in cancer cells: it is associated with an active histone mark, presents as multiple DNA molecules in a single nucleus, and undergoes stochastic segregation during mitosis, leading to population heterogeneity. Furthermore, transformation with the same amplicon can generate either ecDNA or chromosomal HSR-like repetitive structures. Live-cell imaging of ecDNA demonstrated that mitotically lagging ecDNA leads to micronucleation, a phenomenon rarely reported in yeast, and only under conditions of substantial DNA damage^44^. To date, ecDNA biology associated with gene amplification has been studied primarily in cancer or transformed cells, and genome surveillance mechanisms have been thought to constrain gene amplification^45–48^. Our findings that ecDNA and related phenomena, such as HSR formation and micronucleation, also occur in normal yeast cells following transformation suggest that ecDNA biology is not unique to cancer cells but is deeply rooted in fundamental cellular processes conserved across eukaryotes. One possible explanation for the formation of ecDNA in normal yeast cells is that multicellular organisms have evolved more stringent genome surveillance mechanisms than unicellular organisms to suppress gene amplification that could lead to tumorigenesis. Another possibility is that cellular states associated with transformation or transfection may transiently circumvent intrinsic genome surveillance mechanisms, allowing ecDNA formation and propagation. Together with a companion study by King et al. (personal communication/BioRxiv) studying budding yeast 2 micron plasmid as an ecDNA model, our findings highlight the potential of yeast as a genetically tractable model for investigating the underlying mechanisms and biological significance of ecDNA.

### Structural analysis of yeast ecDNA

Previous studies supporting the “episomal” model of gene amplification have suggested that circular DNA precursors undergo multimerization and eventually give rise to cytogenetically detectable DMs^34,36,49^, although the mechanisms underlying this process remain unclear^50^. Our new nanopore-sequencing based pipeline, QURURI, enabled us to reconstruct the complete repeat architecture of episomal ecDNA by analyzing junctional sequences generated through error-prone NHEJ and suggested a model in which precursor ecDNA molecules are generated from introduced amplicon by NHEJ, undergo limited rounds of replication, and subsequently fuse daughter molecules to one another to form larger ecDNAs (Figure 4). Recent studies of ecDNA in cancer cells also reported that ecDNA molecules can fuse via homologous recombination during their propagation, thereby contributing to structural heterogeneity within ecDNA populations^51,52^, suggesting that fusion via recombination is a general property of ecDNA. The length distribution of *ura4^+^* read typically shows one or, less often, two major peaks. These peaks are an integral multiple of the amplicon monomer length, providing an independent confirmation of the major ecDNA structure, i.e. number of direct repeats, in the yeast cells. The occasional presence of two major peaks further suggests the possibility that distinct ecDNA size classes can coexist within the yeast cell. Furthermore, the length distribution of *ura4^+^* raw reads frequently exhibited low level outliers extending beyond the major peak in length (Figures 3D and S3–S5). The longest outlier detected so far is about 65 kb (38 junctions), although its detection depends on sequencing depth (Figure S8). Although we cannot exclude the possibility that these outliers are sequencing artifacts, the junctional analysis of raw reads from the outliers revealed that they shared junctional sequences with those from the major peak that exhibited a similar junction arrangement as well as tandem repeat structures throughout (Figure S9). The coexistence of a major peak (or peaks) and outliers suggests that ecDNA molecules within certain size ranges are preferentially maintained, potentially reflecting a balance between replication and segregation. Thus, these results raise the possibility that ecDNA is not a static entity but rather a dynamic structure even in this yeast system.

### All-or-none segregation of ecDNA

Prior studies with cancer cells reported stochastic ecDNA segregation during mitosis, with daughter-cell inheritance fractions showing an approximately Gaussian distribution consistent with a binomial model of independent random segregation^8,19,21^. In contrast, our live-cell imaging of ecDNA in yeast suggests that all-or-none segregation of ecDNA foci occurs more frequently than expected under independent random segregation when the number of ecDNA foci is sufficiently large to allow a meaningful comparison (Figure 5I). Interestingly, one previous study showed that DM segregation in cancer cells largely follows a binomial distribution also reported occasional deviations from binomial segregation, particularly in cells with high DM copy numbers^53^. Consistent with this, previous live-cell imaging studies have shown that DM/ecDNA molecules can form clusters before mitosis and segregate together into the same daughter cell, suggesting that ecDNA molecules do not always segregate independently^16,54^. These observations led us to speculate that the all-or-none segregation observed in our system may reflect an extreme form of mitotic clustering, in which all ecDNA molecules segregate together as a single unit into one of the two daughter cells. The molecular mechanisms underlying mitotic clustering remain incompletely understood, but a role for ecDNA transcription has been suggested^19^. This raises the possibility that the distinctive architecture of our ecDNA, consisting of tandem repeats of identical transcription unit, might facilitate such clustering and thereby contribute to the observed all-or-none segregation.

### Formation of HSR-like integrated structures

Through detailed molecular analysis of distinct types of *Sch. pombe* transformants, we isolated HSR-type transformants and identified three distinct subtypes: tandem, complex-rearranged, and opposing-tandem. Structural analysis of these HSR-type transformants revealed that tandem- and opposing-tandem subtypes exhibit striking similarity to the same general type of structures we observed in the ecDNAs, namely extensive tandem arrays with common junctional sequences presumably arising from one or a few NHEJ events. In addition, no significant rearrangements were observed at the genomic integration sites in any HSR subtype, even in the complex-rearranged subtype, suggesting that these structures formed extrachromosomally before integration. Thus, the most parsimonious explanation is that the ecDNA formed first and subsequently gave rise to HSRs through chromosomal integration. Consistently, previous studies for illegitimate recombination suggest the possibility that, in some case, integrations of introduced DNA fragments occur after its circularization^55,56^. On the other hand, HSRs that exhibit complex inverted duplication patterns characteristic of repeated BFB cycles and often seen in mammalian HSRs, have not been observed in our system to date. Importantly, although the mechanisms underlying the formation of the opposing-tandem and complex-rearranged HSR subtypes remain to be elucidated, the identification of these subtypes suggests that such complex HSR structures can arise even through an ecDNA integration pathway in cancer cells.

Previous studies with cancer cells have shown that interconversion between ecDNA and HSR can occur during cell proliferation^1,24,30^ and longitudinal studies supporting the episome model suggest that DMs formed through multimerization can subsequently integrated into chromosomes to form HSRs^32,34,35,57^. To detect the conversion of ecDNA into an HSR-like structure, we attempted to isolate derivative clones of an ecDNA strain, in which ecDNA had integrated into chromosomal DNA. To this end, *ura4^+^* ecDNA cells were plated on medium lacking uracil (EMM–Ura), and the resulting colonies were subsequently replica-plated onto 5-FOA plates. Whereas *ura4^+^* ecDNA cells can survive 5-FOA selection by losing ecDNA, derivatives in which *ura4^+^* ecDNA had integrated into the gDNA are expected to exhibit 5-FOA sensitivity. However, despite screening approximately 14,000 colonies, we were unable to isolate any clones showing a 5-FOA-sensitive phenotype. Consistently, nanopore sequencing of *ura4^+^* ecDNA strain detected no split reads connecting the *ura4^+^* amplicon and chromosomal DNA, despite high sequencing coverage (Figure S8C). These results suggest that ecDNA is predominantly maintained as an extrachromosomal element in this yeast system and that its conversion into HSRs may be limited to the period immediately after transformation. Thus, these observations raise the possibility that chromosomal instability in cancer cells facilitates the conversion of ecDNA into HSRs during propagation.

### EcDNA-associated micronucleation in yeast

Our live-cell imaging of ecDNA demonstrated that lagging ecDNA can fail to enter daughter nuclei during mitosis and lead to micronucleation, as has been observed in cancer cells^19,23,24^. Although chromosome-derived micronucleus-like structures have previously been reported in fission yeast, the observation was made in a replication fork mutant that exhibited severe chromosome instability^44^. In contrast, ours were derived from ecDNA and made in a strain without known defects in chromosome maintenance. Thus, to the best of our knowledge, this is the first observation of ecDNA-associated micronucleation in yeast. There are two important remaining questions: what is the fate of these micronucleus-like structures, and what is their biological significance? Importantly, micronuclei can serve as sites of chromothripsis, where enclosed DNA undergoes extensive fragmentation and complex rearrangement^28,58–60^. This raises the intriguing possibility that ecDNA in yeast may also undergo a chromothripsis-like process and that the complex-rearranged HSR subtype (Figure 6B and S7C) may have arisen through such a process before reintegration of ecDNA into the gDNA. Further studies will be required to test these possibilities.

### Replication origins and ecDNA multimerization

Studies of ecDNA in cancer cells suggest that ecDNA replicates once per S phase^61–64^ but exhibits asynchronous replication throughout S phase and altered replication origin, for reasons that remain unclear^65^. In order to stably maintain a population of Ura^+^ cells, the ecDNAs must replicate. Surprisingly, all three amplicons we used to generate ecDNAs lack previously defined replication origins or autonomously replicating sequences (ARS) of *Sch. pombe*^66–69^. This raises the enigma of how the resulting ecDNA acquires replication competence. Importantly, early studies of plasmid transformation in fission yeast suggested that plasmids with no ARS could autonomously replicate in this organism, but only with low transformation efficiency and plasmid multimerization^70–73^. This multimerization was sometimes observed when an ARS sequence was present^70,72,74^. Those observations prompted us to speculate that a process similar to ecDNA formation in our system can also occur with both ARS-containing and non-ARS plasmids. Our inability to isolate transformants carrying monomeric ecDNA suggests that multimerization is essential for establishing replication-competent ecDNA from nonreplicating amplicons. We speculate that replication might be promoted by a low affinity interaction(s) with specific factors, and the formation of the tandem arrays leads to relatively efficient replication through avidity effects; many low affinity interactions collectively lead to efficient replication and maintenance e.g. via chromatin binding elements including ORC. Supporting this idea, previous studies showed that AT-rich DNA fragments derived from intergenic regions, as well as short artificial AT-rich fragments, can acquire ARS activity but only upon dimerization or trimerization^75,76^. Our amplicons also contain relatively AT-rich intergenic regions corresponding to the promoter and terminator (Figure S10), which might function as replication origins when the amplicons multimerize. In contrast, efficient autonomous plasmid replication in *Saccharomyces cerevisiae*, another widely used model yeast, generally requires an ARS^72,77,78^. Consistent with this, we were unable to generate ecDNA using the same transformation strategy with this organism (Figure S11). Interestingly, an earlier study in cancer cells suggested that a circular DNA amplicon as large as 890 kb underwent successive rounds of dimerization, generating cytogenetically detectable dimeric and tetrameric DMs under drug selection^49^, implying that multimerization is not merely a consequence of the small amplicon size. Studying the regulation of yeast ecDNA replication could provide fundamental insights into the plasticity of replication origin establishment and its implications for ecDNA multimerization.

### Conclusion

Several distinctive features make our yeast system an attractive model for studying ecDNA biology. These include its amenability to genetic screening, the ease of inducing de novo ecDNA formation, and the extensive knowledge and mutant resources from decades of cell cycle and chromosome dynamics research. Elucidating the mechanisms and biological significance of ecDNA-related phenomena in a noncancer context may provide insights into whether the corresponding phenomena observed in cancer cells arise from fundamental cellular processes conserved across eukaryotes, thereby expanding the study of ecDNA biology beyond cancer.

### Experimental Procedures

#### Sch. pombe strains and genetic manipulations

All strains used in this study are described in Table S1. Standard media and methods were used for genetic manipulations. A PCR-based method was used for deletion of target genes, and gene disruptions were confirmed by colony-PCR and Southern blotting, if required. Transformations by lithium acetate procedure was performed as described previously (https://www.baumann-lab.org/documents/Nurselab_fissionyeasthandbook_000.pdf). Following transformation by either method, cells were plated onto about 10 Petri dishes of Edinburgh minimal medium (EMM) lacking uracil or leucine (EMM–Ura or EMM–Leu). After single colonies were isolated from the transformation plate, their Ura^+^ phenotypes were examined by restreaking them on EMM–Ura plate and EMM+FOA plates containing 0.1% 5-fluoroorotic acid (FOA), which is toxic to cells expressing *ura4^+^*.

#### S. cerevisiae strains and genetic manipulations

All strains used in this study are described in Table S1. Standard media and methods were used for genetic manipulations. Transformations were performed using the canonical lithium acetate procedure but without carrier DNA. The auxotrophic *S. cerevisiae* strain BY4741 (*MAT**a**, ura3Δ0, leu2Δ0, met15Δ0, his3Δ1*), was inoculated into 5 ml YPD and grown overnight at 30 °C. The overnight culture was diluted into 20 mL of fresh YPD medium to an OD600 of 0.15. After incubation for 4 h at 30℃ until the OD600 reached >0.5, the culture was centrifuged at 3000 x g for 3 min at room temperature. The cells were washed sequentially with 20 mL of ddH2O and 20 mL of 0.1 M LiOAc, and then transferred into 1.5 mL tube. After centrifugation at 3000 x g for 1m and removal of supernatant, cells were resuspended in 200μL of 0.1 M LiOAc. Cells were kept on ice prior to transformation. A lithium acetate/PEG transformation master mix (265μL of 44% PEG 3350, 36μL of 1 M LiOAc for each transformation) was prepared immediately before use. The master mix was vortexed thoroughly, and 301 μL was dispensed into each transformation tube. Then, 50 μL of cell suspension was added, and the mixture was vortexed for 10s. One µg transforming DNA was added, followed by vortexing for an additional 10s. The tubes were incubated at 30 °C for 30 min. After incubation, the samples were subjected to heat shock at 42 °C for 15 min. Cells were then centrifuged at 3,000 × g for 3 min at room temperature, and the supernatant was removed. The cell pellet was resuspended in 400μL of 5 mM CaCl2 and plated on the appropriate selective medium. *URA3* and *spHIS5* PCR products were amplified from FY4 genome DNA and from plasmid pLP402, respectively, using Prime Star GXL Premix (Takara, cat#R051A). Amplicons were purified using a DNA Clean & Concentrator-25 (Zymo Research, cat#D4005) and used for transformation.

#### Estimation of ura4^+^ copy number by qPCR

To estimate *ura4^+^* copy number of each transformant, isolated clones were independently cultured in 2 mL EMM medium under selection (–uracil or –leucine). Cells were harvested at late-log phase by centrifugation and washed once with 1 mL of 1× TE buffer. The cell pellet was resuspended in 450μl of a solution containing 0.1 M EDTA [pH 7.5], 1 M sorbitol, 1 mg/mL Zymolyase 100T, and 10 mM DTT and incubated at 36 °C for 60 min with occasional vortexing. Cells were collected by centrifugation at 3,500 rpm for 3 min at 4 °C and resuspended in 140 μL of lysis buffer containing 0.1 M Tris-HCl [pH 7.5], 50 mM EDTA [pH 7.5], and 1% SDS. The suspension was incubated at 65 °C for 40 min. Subsequently, 140 μL of 5 M potassium acetate was added, and the samples were incubated on ice for 5 min. After centrifugation at 13,000 rpm for 10 min at 4 °C, the supernatant was transferred to a new tube and mixed with 600 μL isopropanol. Samples were incubated at −20 °C for 20 min and centrifuged at 13,000 rpm for 10 min at 4 °C. The DNA pellet was gently washed with 70% ethanol and immediately resuspended in 400μL of 1× TE buffer containing 50 μg/mL RNase A. The samples were then incubated at 37 °C for 20 min and then at 65 °C for 10 min. The samples were subsequently extracted with phenol–chloroform–isoamyl alcohol (25:24:1, v/v/v), followed by extraction with chloroform. DNA was ethanol-precipitated and finally resuspended in 30 μl milliQ water. qPCR was performed with Taq polymerase and qPCR buffer (100 mM Tris-HCl [pH 8.8], 750 mM Trehalose dihydrate, 0.1% [w/v] Tween-20, and 500 mM betaine) containing SYBR Green I, with the Thermal Cycler Dice Real time system TP800 (Takara). Enrichment relative to euchromatic *act1^+^* was evaluated, and the values of transformants were normalized to that of the wild type containing one copy of the endogenous *ura4^+^*. Technical duplication of qPCR was performed to confirm reproducibility, and average values were reported. The primers used for this analysis are listed in Table S2.

#### Evaluation of ura4^+^ ecDNA stability during mitosis

The fraction of cells harboring ecDNA under selective condition was assessed by replica plating, as described previously^70^. Specifically, transformed cells were grown under selective condition in liquid culture (EMM–Ura), and a suitable dilution was plated onto yeast extract with supplements (YES) medium plates supplemented with uracil. Note that even cells that have lost the *ura4^+^* array are able to grow on YES plates supplemented with uracil. After incubation at 30℃ for 2–3 days, resultant colonies were replicated to EMM-uracil, and the ratio of colonies capable of growth under selective condition was determined. This allowed calculation of the approximate percentage of cells that retained *ura4^+^* ecDNA under selective conditions in the first liquid cultures. Because ecDNA could also be lost during colony formation under nonselective conditions, this assay may overestimate the fraction of cells that had lost ecDNA at the time of plating. On the other hand, the loss rate of the Ura+ phenotype per cell division was evaluated by pedigree analysis. Cells derived from colonies formed on EMM–Ura plate were transferred onto YES plates supplemented with uracil. After each mitotic division, the daughter cells were separated by micromanipulation. After four to six divisions, the plates were incubated at 30℃ for 2–3 days to develop colonies. Subsequently, Ura^+^ phenotypes of resultant colonies were evaluated on EMM–Ura plates, and inheritance and loss of *ura4^+^* array during division under non-selective conditions was evaluated. Again, since *ura4^+^* ecDNA could also be lost during colony formation under non-selective conditions, the estimated loss rate may represent an overestimate of the actual loss rate.

#### Evaluation of ura4^+^ ecDNA inheritance during meiosis

Transformants were crossed with the *h^-^ ura4-D18* strain on SPA medium at 25℃. Tetrad analysis was performed on YES plates supplemented with uracil using a micromanipulator. The Ura^+^ phenotype of resultant progenies was evaluated, and it was assumed that the Ura^−^ clones were derived from spores in which the *ura4^+^* ecDNA was lost during meiosis.

#### iPCR and Sanger Sequencing

iPCR (inverse PCR) was performed using KOD-Plus-Neo (TOYOBO, cat#KOD-401) with primers (oTAS-51; oTAS-52) that amplified junctions between tandemly repeated *ura4^+^*. The iPCR conditions were as follows: denaturation for 2 min at 94℃ followed by 30 amplification cycles (98℃ for 10s, 55℃ for 30s, and 68℃ 1 min), and a final elongation at 68℃ for 4 min. Resultant iPCR products were purified using a FastGene Gel/PCR Extraction Kit (NIPPON Genetics, FG-91302), and Sanger sequencing was performed with a Bigdye Terminator v3.1 Cycle Sequencing Kit (Applied Biosystems, cat#4337457) and 3730 DNA Analyzer (Applied Biosystems). Primers used for this analysis are listed in Table S2.

#### Southern blot analysis

Southern blotting was performed as described previously^79^. Total DNA prepared from cells grown under selective pressure (EMM–Ura or EMM–Leu) were used. To verify whether bands were derived from circular DNA molecules, Plasmid-Safe ATP-Dependent DNase (Epicenter, cat#E3101K), which degrades linear dsDNA or ssDNA as well as closed circular ssDNA but not closed circular dsDNA, was used. Before using Plasmid-Safe ATP-Dependent DNase treatment, total DNA was digested with HindIII. Following purification by phenol-chloroform extraction and ethanol precipitation, digested DNA was subjected to Plasmid-Safe ATP-Dependent DNase treatment, according to the manufacturer’s instructions with the exception that the incubation time was extended to overnight. The treated DNA samples were further purified by phenol-chloroform extraction and ethanol precipitation before Southern blotting analysis. The primers used for Southern blot analyses are listed in Table S2.

#### FISH analysis of ura4^+^ ecDNA

FISH was performed as described previously^80^ with the following modifications. For preparation of the FISH probe templates, a 1.8 kb *ura4^+^* HindIII PCR fragment (oTAS-7; oTAS-8) was digested by incubation with DdeI, in a 100 μl reaction volume at 37℃ overnight. The digested DNA fragments were purified by phenol-chloroform extraction and ethanol precipitation, and resuspended with 20 μl nuclease-free water. This FISH probe was labeled with Cy5-dCTP (Cytiva, cat#PA55021) using the Random Primer DNA Labeling Kit Ver.2 (Takara, cat# 6045). After inactivation of the Klenow enzyme by heat denaturation, the labeled FISH probe was purified by phenol-chloroform extraction and ethanol precipitation. Cells grown under selective pressure (EMM-uracil) were fixed at log phase and subjected to FISH analysis as previously described^80^ with the exception that the IF step was replaced by blocking with PEMBAL (100mM PIPES [pH6.9], 1mM EGTA, 1mM MgSO4, 1% BSA, 100mM Lysine hydrochloride, 0.1% NaN3). All images were acquired with Zeiss Axio Imager M1 microscope equipped with a 100**×** objective (Plan Apochromat, 100x/1.40 Oil). The primers used for this analysis are listed in Table S2.

#### ChIP-qPCR

ChIP-qPCR was performed as described previously^79^. Briefly, 50 mL of EMM–Ura culture at a density of 5 × 10^6^ cells/mL was fixed with 1% formaldehyde (Nacalai Tesque, cat#16223-55) for 20 min at 25℃. After quenching with 150 mM glycine, cells were harvested and then resuspended in lysis buffer supplemented with protease inhibitors. After homogenization using a bead shocker (Yasui Kikai), lysates were centrifuged at 15,000 rpm for 60 min at 4℃. The pellets were resuspended in 2 mL lysis buffer and sonicated using a Bioruptor (Cosmo Bio, UCD-250) for 12 min (1 s ON and 2 s OFF at power H). After centrifuging lysates at 15,000 rpm for 15 min, resultant supernatants were used as whole cell extract (WCE). Each ChIP experiment was performed with 50 μL of a 50% slurry of Dynabeads M-280 Sheep anti-Mouse IgG (Thermo Fisher, cat# 11202D) bound to the appropriate antibodies. Antibodies used were as follows: 1 μL of H3K9me2 antibody (mAbProtein, m5.1.1; a gift from Takeshi Urano, Shimane University); 2 μL of anti-Histone H3 antibody (Millipore, cat# 07-690); and 0.5 μL of anti-H3K36me3 (13C9 2 mg/mL, a gift from Hiroshi Kimura). Note that the H3K9me2 antibody (mAbProtein, m5.1.1) recognizes H3K9 mono-, di-, and trimethylation (Takeshi Urano, personal communication). After incubating 500 μL lysates and beads at 4℃ for 2 h with rotation, beads were collected and washed. Beads were resuspended in 100 μL TE buffer, and treated with RNase A and Proteinase K. After de-crosslinking by incubation overnight at 65℃, immunoprecipitated DNA was recovered using a FastGene Gel/PCR Extraction Kit (NIPPON Genetics, FG-91302). WCE samples, which were subjected to the same treatments, were purified by phenol-chloroform extraction and ethanol precipitation with glycogen. The amount of immunoprecipitated H3K9me or H3K36me relative to the input WCE (input%) was normalized to that of H3. Error bars represent SEM; n = 3 biological replicates. P-values were determined using a two-sided Student’s t-test. The primers used for analysis are listed in Table S2.

#### Nanopore sequencing

Total DNA was extracted by NucleoBond HMW DNA (Takara, cat# 740160.20) according to the manufacturer’s instructions with the following modifications. 100 mL of log phase culture with EMM - uracil were collected and washed by 1× TE buffer. Cells were resuspended in 2 mL of 0.1 M EDTA [pH7.5], 1M Sorbitol, 10mM DTT, 1 mg/mL Zymolyase 100T (United States Biological, cat#Z1004) and followed by incubation at 37℃ for 2 h. After adding 5 mL of Lysis buffer H1 and 200 µL of liquid proteinase K, the sample was incubated at 50℃ for 1 h. After cooling to room temperature, RNase A treatment was performed by adding 120 µL of 20 mg/mL PureLink^TM^ RNase A (ThermoFisher, cat#12091021) followed by incubation at room temperature for 20 min. For isopropanol precipitation, samples in 15 mL tubes were centrifuged at 13,000rpm from 30 min at 4℃. For preparation of the tagmentation library for nanopore sequencing, the Rapid Barcoding Kit 24 V14 (ONT, SQK-RBK114.24) was used according to the manufacturer’s instructions, and nanopore sequencing was performed on a GridION platform (ONT) using MinION/GridION Flow Cell R10 version (ONT, FLO-MIN114). Sequences determined for ecDNAs and HSRs reported here have been deposited in the NCBI Sequence Read Archive (SRA) under BioProject accession number PRJNA1570449.

#### Structural analysis of HSR-like structures

De novo assembly of nanopore sequencing reads from HSR-type strains was performed locally on a GridION device using the EPI2ME Labs wf-bacterial-genomes workflow v0.2.14 with Nextflow v22.04.5. Reads were assembled using Flye v2.9.2-b1786 and polished using Medaka v1.7.2. Because assembly using the default workflow settings was unsuccessful for strains yTAS-1035 and yTAS-1031, reads ≥30 kb were extracted using SeqKit (seqkit seq --min-len 30000) and used for de novo assembly with Flye v2.9.2-b1786 in metagenome mode (--meta) for these strains. The resulting draft assemblies were polished with Medaka v1.7.2 using the complete, unfiltered read set. To analyze HSR-like structures and junctions between copies of the introduced DNA fragment, we developed a custom script that performs BLASTN searches against an input FASTA file using the introduced fragment as the query and outputs the BLASTN hits and junction sequences in GFF3 format. The custom script used for this analysis is available on GitHub at https://github.com/Mahsa-Math/Yeast-ecDNA.

#### Development of nanopore-sequencing analysis pipeline QURURI

##### Input and junction-chain representation

QURURI takes as input a tabular BLASTN alignment (outfmt 6) containing alignments between sequencing reads and a reference query sequence, together with a user-defined minimum junction-support percentage. For each sequencing read containing at least one junction that passes the support threshold, QURURI constructs an ordered junction chain *P_r_* = (*j*_{*r*1_}, … , *j*_{*r*_*_k_*_}_), where each junction represents the transition between two consecutive alignments of the reference sequence along the read. Each junction is classified as adjacent, overlapping, or disjoint based on the relative positions of two consecutive alignments. The junction is further identified by the size of any overlap or gap and the corresponding alignment coordinates. Reads with no valid junction chain are excluded from assembly construction. To identify recurrent junctions, let R_j denote the set of distinct reads supporting junction j and let *R_U_* = ⋃_j_ *R*_j_. A junction is retained when 100|*R*_j_|/|*R_U_*| ≥ *τ*, where *τ* is the specified percentage threshold. The denominator therefore counts reads supporting at least one observed junction, rather than all reads with a BLASTN hit. The initial parsing, alignment filtering, and junction-chain construction are performed by functions imported from an accompanying preprocessing module.

##### Compatibility and overlap graph

QURURI constructs a directed overlap graph *H* = (*U*, *A*), where each vertex represents a distinct junction chain derived from sequencing reads. Junction chains may contain undetermined positions, denoted (*X*). Two junctions are compatible if they are identical or at least one is undetermined. Before constructing the graph, QURURI discards a read chain when it is compatible, position by position, with a contiguous substring of a strictly longer chain. Identical remaining chains are collapsed into a single representative, without discarding the original reads for subsequent support calculations. Let (*P* = {*P*_1_, … , *P_m_*}) denote the resulting distinct chains, with one vertex in (*U*) for each chain (*P*_j_). An arc (*i*, *k*) is added when a suffix of (*P_i_*) of length (*o*) matches a prefix of (*P_k_*) of the same length, subject to two conditions: no position contains conflicting definite junctions, and at least one position contains the same definite junction on both sides. Thus, (*X*) is treated as a wildcard but cannot, by itself, establish an overlap. For each ordered pair of distinct chains, the algorithm scans overlap lengths in decreasing order and assigns the arc the first admissible overlap length (*o*_{*ik*}_). Only lengths above an internally calculated lower bound are considered.

##### Candidate circular assemblies

QURURI enumerates directed simple cycles in *H* to generate candidate circular junction assemblies. For a cycle (*i*_1_, … , *i_t_*, *i*_1_), the corresponding assembly *A* is obtained by concatenating the chains in cycle order after removing from each *P_i_* its terminal *o_i_*_,*i*+1_ junctions, which are represented by the beginning of the next chain. The resulting junction string is interpreted cyclically. Candidate assemblies with no junctions or with length exceeding an estimated maximum assembly length *L_max_* are discarded. Assemblies are also deduplicated up to cyclic rotation using wildcard-compatible junction matching. The maximum length *L_max_* is calculated from the observed read-chain lengths using the longest chain and a series of quantile-based bounds. Enumeration proceeds through increasing graph-cycle length bounds and stops according to a bound derived from the first cycle length yielding a candidate. Optional limits on the number of cycles examined at each bound and on the total number of distinct candidate assemblies can terminate the search earlier. Consequently, the algorithm searches a constrained set of candidate assemblies and does not claim exhaustive enumeration of all possible circular sequences.

##### Read-supported ambiguity resolution and assembly selection

For a candidate circular assembly *A* = (*a*_1_, … , *a_L_*), a read chain *P_r_* is considered compatible if it matches *A* at at least one cyclic starting position, with indices taken modulo *L* and *X* treated as an undetermined junction. Formally, *M*(*A*, *r*) = {*s* ∈ {0, … , *L* − 1}: *a*_(*s*+ℎ_ *_mod L_*_)_ ≃ *j_r_*_,ℎ=1_ *for every* ℎ = 0, … , |*P_r_*| − 1}, where ≃ denotes wildcard-compatible matching. During evaluation, reads are processed in descending order of junction-chain length. If a read has exactly one compatible starting position, its definite junctions are used to replace *X* entries at corresponding assembly positions; reads with multiple possible placements do not resolve ambiguous positions. Read support is counted as *S*(*A*) = ∑*_r_* 1{|*M*(*A*, *r*)| > 0}, over all valid read chains, including reads removed from graph construction as redundant. The algorithm retains only anchored candidates containing at least one definite junction after resolution. Among these, it selects an assembly maximizing *S*(*A*), breaking ties by minimizing the number *X*(*A*) of unresolved positions: *A*^∗^ = arg *max_A_* (*S*(*A*), −*X*(*A*)) in lexicographic order. The same selection rule is applied separately to candidates of each assembly length, providing both a global best assembly and a best-supported assembly for each represented length. In exact ties, the first encountered candidate is retained.

##### Outputs and implementation considerations

QURURI reports the selected cyclic junction sequence, its length in junctions, the number of supporting valid reads, and the number of unresolved *X* positions. It additionally exports the best anchored assembly for each represented junction-string length and lists reads that do and do not match each reported assembly. Reads with BLASTN hits but no valid junction chain are reported separately; reads containing consecutive alignments of opposite orientations are also flagged. An optional exporter converts junction identifiers into tentative breakpoint notation using the query-sequence length and a plus-strand coordinate convention. This conversion is descriptive and should not be interpreted as an independently validated breakpoint reconstruction. The assembly procedure operates on junction order and read compatibility; it does not directly infer nucleotide-level consensus sequence or independently validate circular DNA molecules.

##### Establishment of a *lacI-lacO*-based live-cell imaging system for ecDNA in fission yeast

To establish a *lacI-lacO*-based live-cell imaging system^81^ for ecDNA in fission yeast, we generated a strain in which an expression cassette of GFP (S65T, A206K)-*lacI*Δ11-NLS fusion protein driven by the thiamine-regulatable nmt81 promoter was integrated into the endogenous *leu1^+^* locus. The GFP(S65T)-*lacI*-NLS sequence was amplified from gDNA of the MKY7A-4 cen1-GFP strain^82^ using primers oTAS-70 and oTAS-71, and assembled with pREP81^83^ linearized with NdeI and XmaI using NEBuilder HiFi DNA Assembly Master Mix (New England Biolabs, cat#E2621) according to the manufacturer’s instructions, generating pTAS-7. Note that the LacI protein derived from MKY7A-4 lacks the C-terminal 11 amino acids required for tetramer formation, which could otherwise affect the behavior of GFP-LacI-bound DNA complex^81,84^. The fragment containing the *nmt81* promoter, GFP (S65T)-*lacI*-NLS coding sequence, and *nmt1* terminator was then amplified from pTAS-7 using oTAS-72 and oTAS-73 and assembled into the *leu1^+^* locus integration plasmid pAP-509^79^ linearized with SpeI and SapI, using NEBuilder HiFi DNA Assembly as described above, generating pTAS-44. Finally, the A206K mutation, which suppresses dimerization of GFP^85^, was introduced into pTAS-44 by iPCR using oTAS-133 and oTAS-134, generating pTAS-60. The sequence of each plasmid was verified by whole-plasmid sequencing (Plasmidsaurus) after each cloning step. pTAS-60 was linearized at the NruI site within its *leu1^+^* fragment and transformed into the parental strain yTAS-122 (*leu1-32 ura4-D18)*, and Leu^+^ transformants were isolated. Single-copy integration of pTAS-60 at the endogenous *leu1* locus was confirmed by colony PCR using oTAS-74 and oTAS-75 with KOD Xtreme Hot Start DNA polymerase (MilliporeSigma, cat#71975) and subsequent Southern blotting, and the resulting strain was designated yTAS-653. To visualize chromatin, we also generated a derivative strain, yTAS-1175, in which mRFP was fused to the C terminus of Hht1 (histone H3 h3.1). To generate a template for an inside-out *ura4*^+^ gene fragment harboring an 8-mer lacO array, the inside-out *ura4*^+^ gene sequence was first amplified from gDNA of a4-8 by iPCR using oTAS-87 and oTAS-88 and cloned into pBlueScript KS II (+) between the SacI and KpnI restriction sites by T4 DNA ligase (New England Biolabs, cat#M0202), generating pTAS-28. An EcoRI restriction site was subsequently introduced at the junction between the 3’ and 5’ end of *ura4^+^* in pTAS-28 by iPCR using oTAS-8 and oTAS-106, yielding pTAS-39. To clone an 8-mer lacO array, pAFS59^86^ was first digested with EcoRI, and the resulting fragments were separated by agarose gel electrophoresis. The 292 bp fragment containing an 8-mer lacO array was excised from the gel and purified by Zymoclean Gel Recovery kit (Zymo Research, cat#D4002). The purified fragment was then cloned into the EcoRI site of pTAS-39. Four candidate clones were analyzed by whole-plasmid sequencing (Plasmidsaurus) and one with the expected sequence in the correct orientation was designated pTAS-54. This plasmid was used as a template for PCR using oTAS-99 and oTAS-100 to amplify an inside-out *ura4^+^* gene fragment harboring an 8-mer lacO array. The resulting PCR fragment was transformed into yTAS-653 and yTAS-1175, and Ura+ transformants were isolated in the presence of thiamine to suppress the expression of GFP (S65T, A206K)-LacI-NLS fusion protein, which might otherwise affect ecDNA formation. After isolation of independent transformants from single colonies, the expression of GFP (S65T, A206K)-LacI-NLS fusion protein was induced by transferring the precultured cells to liquid medium lacking thiamine and culturing for at least 14 h.

#### Still imaging

Selectively grown cells (EMM–Ura) were collected at log phase, and the concentration was adjusted to 2.5 × 10^6^ cells/mL by dilution with medium. 400 μL of the cell suspended solution was loaded on the chamber made of Sticky-Slide 8 well (ibidi, cat#80828) and 1.5H Glass Coverslip for sticky-slide (ibidi, cat#10812). The coverslip was treated with oxygen plasma using a Zepto One plasma system (Diener electronic), coated with 0.2 mg/mL Lectin (Sigma-Aldrich, L1395-5MG) for 5 minutes, and air-dried before cell loading. After incubation at 30℃ for 30 min to allow attachment, the supernatant was removed and the chamber was washed with 200μL of medium by pipetting up and down three times and adding new 200μL of medium to remove floating cells. Images were acquired using an epifluorescence Nikon Ti-E microscope, equipped with lasers emitting at 488 nm (for GFP) and 561 nm (for RFP), with a Photometrics Prime BSI Express sCMOS camera and controlled by Micro-Manager^87^. Images of approximately 134 **×** 134 μm fields of view (FOVs) (effective pixel size: 65 **×** 65 nm) were captured every 250 nm as 9 μm Z-stacks through an oil-immersion Olympus 60X UPlanXApo (NA=1.4) lens with 1.5x zoom. All images across experiments were acquired with the same laser power and exposure parameters, over the course of 3 weeks. The following strains were used in this experiment: negative control (yTAS-1253), ecDNA-type (yTAS-1202), and HSR-type (yTAS-1501).

#### Image processing and analysis

Cell detection was done on maximum intensity projections of each image by independently segmenting nuclei and cell bodies using Cellpose^88^ and custom models, trained on an equivalent but independent set of *Sch. pombe* images. Nuclei were detected using the nuclear signal produced by the histone H3(h3.1)-mRFP fusion, whereas cell bodies were detected using the bright field channel. Nuclei and cell bodies for each image were subsequently matched using a custom Python script and the resulting cell masks. For successful matching, both of the following conditions had to be met: a minimum of 10px overlap between nuclear and cell mask and a minimum of 5% of the nuclear mask area had to overlap the cell body area. Only cell bodies containing nuclei were analyzed. Orphan nuclei (not matched to a cell body) and empty cell bodies (not matched to a nucleus) were excluded from further analysis. Nuclei counts per cell were performed, to exclude multinucleated cells, and to distinguish single cells from cells with 2 nuclei, undergoing division.

Using the segmentation masks as reference, a series of fluorescence intensity metrics were obtained for all cells and nuclei, as well as from background regions. For each image and fluorescence channel, the minimum fluorescence intensity value of the background region was subtracted from all the nuclei in the image.

GFP and RFP foci (or spot) detection was done on single-channel maximum intensity projections using Spotiflow^89^ and a model trained on an equivalent, but independent set of *Sch. Pombe* images. Foci were assigned to each cell by overlapping their coordinates and the segmentation masks. Foci located outside of cells, inside orphan nuclei or inside cells with no detected nucleus were excluded from further analysis. Background subtraction was performed for all foci in each image using the corresponding background minima, as done for nuclei (see above). To eliminate false positive GFP foci, we assessed the fluorescence intensity distribution of GFP foci after background subtraction in all strains. Only foci with intensity above the 90% percentile of intensities found in the control strain (no true foci) were considered true positives in strains with putative ecDNA or HSR foci (Figure S6D). GFP foci were subsequently classified as nuclear or cytoplasmic depending on their location within the cell. We noticed frequent localization of GFP foci in the periphery of the nuclei. To avoid erroneous assignment of these to the cytoplasm due to imperfect segmentation of nuclear edges, we dilated nuclear masks by 15px (approximately 1 μm) prior to foci classification. We scanned a series of dilation factors from 1 to 30px and saw an increase in nuclear assignment from approximately 40% to a plateau of 60% after 10-15px dilation (Figure S6E). Because cytoplasmic RFP foci were rare across all strains, automated detection was deemed insufficiently reliable for accurate quantification. Therefore, we did a blind, manual scoring of cytoplasmic RFP foci, whereby one user scored foci on the RFP channel of images with random IDs and another user mapped IDs to the original image and processed the counts.

#### Live-cell time-lapse fluorescence imaging with microfluidic plate

Live-cell time-lapse imaging was performed using a Nikon Eclipse Ti inverted TIRF (Total Internal Reflection Fluorescence) microscope integrated with a microfluidic perfusion system (CellASIC ONIX2 Microfluidic System CAX2-S0000 and CellASIC ONIX plate for haploid yeast cells; Millipore, cat# Y04C-02-5PK). Cells grown under selective conditions (EMM–Ura) were collected at log phase, concentrated to 40 × 10^6^ cells/mL by centrifugation and removal of the supernatant. 50 µL of the cell suspension was first loaded into a cell inlet of the microfluidic plate, and then introduced into the height-restricted microfluid chambers by applying 8 psi for 5s. Untrapped cells were removed by perfusing EMM–Ura medium from two solution inlet wells at 5 psi for 5 min. During imaging, fresh EMM–Ura medium was continuously perfused into the cell chamber from 6 solution inlet wells at 1 psi to maintain steady growth conditions. Time-lapse images were obtained at 2 min or 5 min intervals for 20 h using highly inclined and laminated optical sheet (HILO) illumination. The microscope was equipped with a Prime 95B sCMOS camera (Photometrics), a 100**×** oil-immersion objective (Nikon Plan Apo, 100x/1.40 Oil ∞/0.17 Ph3 DM), and a Nano-Drive stage (Mad City Labs). Focus stability in the z-direction was maintained using the Nikon Perfect Focus System throughout imaging. Fiji was then used to generate movies and montage images for subsequent analyses. Segregation of *ura4^+^* ecDNA carrying a *lacO* array was analyzed by time-lapse live-cell fluorescence microscopy over 20 hours, allowing GFP focus inheritance to be followed for up to six consecutive generations. GFP focus inheritance was manually annotated after each cell division. Because GFP foci move dynamically within the nucleus during the cell cycle and closely spaced foci cannot always be resolved as individual diffraction-limited spots, the number of visible foci varied over time. Therefore, the maximum number of GFP foci observed between two consecutive cell divisions was used as a conservative estimate of the minimum ecDNA copy number for that generation. This approach minimizes underestimation arising from transient overlap of neighboring foci or temporary loss of foci from the imaging focal plane.

##### Theoretical Modeling of Random Segregation

To determine whether the observed frequency of all-or-none ecDNA segregation could be explained by random, independent partitioning during cell division, ecDNA inheritance was modeled using a binomial distribution. Assuming that each ecDNA molecule segregates independently into either daughter cell with equal probability (p = 0.5), the probability that one daughter cell inherits *k* ecDNA molecules from a mother cell containing *n* molecules is given by:

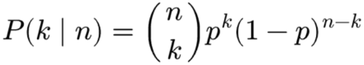

where:

- *n* is the total ecDNA copy number in the mother cell,
- *p* = 0.5 assumes equal probability of inheritance per copy,
- *k* is the number of copies inherited by one daughter cell.

Probability mass functions were computed for n = 1 to 10.

Under this model, the probability that a daughter cell inherits no ecDNA molecules (complete loss) is *P*(*k* = 0 | *n*) = (1/2)*^n^*, and the probability that all *n* molecules segregate together into a single daughter (all-or-none inheritance) is

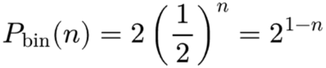

Probability mass functions were calculated for mother cells containing *n* = 0 to 10 ecDNA molecules to visualize how rapidly these probabilities decay with increasing copy number.

Time-lapse microscopy was used to identify individual cell divisions and classify each as either *all-or-none*, in which all detectable ecDNA foci were inherited by a single daughter cell, or *shared*, in which foci were distributed between both daughters. Because diffraction-limited GFP-LacI foci may each contain more than one ecDNA molecule, and because some foci may go undetected when they lie outside the imaging focal plane, the true copy number of a given cell could not be determined directly.

To account for this uncertainty, all analyses were performed using minimum observable copy number thresholds rather than exact counts: segregation probabilities were calculated for divisions containing at least *k* fluorescent foci (*k* ≥ 1, 2, 3, …), avoiding the need to assign exact copy numbers to partially resolved signals.

For each threshold, the experimental probability of all-or-none segregation was calculated as

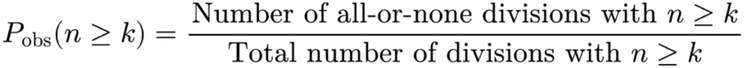

The corresponding theoretical expectation was generated by averaging *P_bin_*(*m*) across all observed divisions satisfying *n* ≥ *k*, producing a null prediction directly comparable to the experimentally measured cumulative probabilities.

To estimate the uncertainty of the experimental probabilities, 95% confidence intervals were obtained by bootstrap resampling of the observed cell divisions (1,000 replicates). For each replicate, the probability of all-or-none segregation was recalculated, and the 2.5th and 97.5th percentiles of the resulting distribution were used to define the confidence interval. Mean probabilities and standard errors for each threshold are shown in Figure 5H, while Figure 5I displays the observed probability at each minimum copy-number threshold together with its corresponding 95% confidence interval and the binomial null expectation.

## Resource availability

Strains and plasmids are available upon request. The QURURI source code is publicly available at: https://github.com/Mahsa-Math/Yeast-ecDNA. The repository includes detailed documentation, example datasets, and scripts for reproducing key results presented in this study.

## Acknowledgments

We thank Paul Mischel, Andrea Ventura, Anton Henssen, and other members of the eDyNAmiC Consortium for many helpful discussions. Tom Kelly provided helpful insights into *Sch. pombe* origins of replication. Aleksandra Wudzinska and Alba Ballerini shared valuable advice on nanopore sequencing. We are grateful to Holt lab members for their advice and assistance with microscopy. We thank our group members, especially Greg Goldberg and Xiaohan Wang for helpful discussions.

## Author contributions

T.A., Y.M. and J.D.B. conceived the study. K.Z., T.A. and V.B. developed the analysis pipeline and script, which M.F finalized. N.S. and T.L. performed static microscopy and image analysis. D.D., T.S. and L.J.H. performed time-lapse imaging and analyzed the resulting data. M.G. and D.F. performed de novo assembly of HSR-like structures. S.T. assisted with qPCR experiments. T.A. contributed to all experimental work. All authors reviewed and edited the manuscript. T.A. and J.D.B wrote and edited the manuscript.

## Figure Legends

**Supplemental Figure 1 | ecDNA generation is not restricted to the *ura4^+^* amplicon** (A) Schematics of experimental strategy for *LEU2* ecDNA generation. A *LEU2* amplicon derived from *S. cerevisiae* was introduced into the *Sch. pombe leu1-32* mutant, whose leucine auxotrophy can be complemented by *LEU2* gene. *LEU2* has no homologous sequences to the *Sch. pombe* genome. Resulting transformants were isolated on EMM–Leu plates. (B) Southern blot of *LEU2* transformants with/without HindIII digestion. *LEU2* fragment lacks HindIII restriction sites. Asterisks mark transformants harboring *LEU2* ecDNA, as indicated by presence of distinct bands in undigested samples whose patterns remained unchanged following HindIII digestion. Results for *rad3Δ::LEU2* strain and the parental *leu1-32* strain are also shown as positive and negative controls, respectively. (C) Southern blot of Leu^+^ transformants with AccI digestion. Schematics of tandem and inverted *LEU2* repeat with AccI digestion are also shown. Black rectangle indicates position of *LEU2* probe. (D) Schematics of experimental strategy for *ade6^+^* ecDNA generation. The *ade6^+^* is an endogenous gene required for growth on EMM–Ade medium. *ade6^+^* PCR amplicons were transformed into *bub1-ade6-vtc4Δ* strain, in which the endogenous *ade6^+^* locus (III:1,315,436-1,318,531) was replaced with the *natMX6* marker gene. Note that 5’end of the *bub1^+^* gene and 3’end of *vtc4^+^* genes were replaced with the marker gene in this host strain. Resulting Ade^+^ transformants were isolated on EMM–Ade plates. (E) Southern blot of Ade^+^ transformants with/without KpnI digestion. Note that the introduced *ade6^+^* fragment contains no KpnI restriction sites. Untransformed strain is also shown as a negative control. Asterisks mark transformants harboring *ade6^+^* ecDNA, as indicated by the presence of distinct bands undigested samples whose patterns remained unchanged following KpnI digestion. (F) Representative image showing the variegated colony-color phenotype of the *ade6^+^* ecDNA strain (1aW-2) on rich yeast extract with supplements (YES) medium containing a low concentration of adenine, which permits cells that have lost *ade6^+^* to form red colonies. The Petri dish illustration was obtained from BioRender.com (full license).

**Supplemental Figure 2 | ecDNA preferentially forms tandem-repeat structures whose junction sites were ligated by error-prone NHEJ.** (A) Southern blot analysis of additional Ura^+^ transformants harboring *ura4^+^* ecDNA. To determine whether each *ura4^+^* ecDNA is composed of tandem or inverted *ura4^+^* repeats, Southern blot analyses were performed using two restriction enzymes, EcoRV (upper) and DraIII (lower), both of which can distinguish between tandem and inverted *ura4^+^* repeats. Schematic representations of EcoRV and DraIII digestion patterns for tandem and inverted *ura4^+^* repeats are shown on the right. The black rectangle indicates the position of the *ura4^+^* probe. All analyzed *ura4^+^* ecDNAs consisted of tandem *ura4^+^* repeats, except for those in the two clones indicated by arrows. (B) Sanger sequencing of iPCR amplicons derived from junctions between *ura4^+^* repeats in readable clones. The top sequence provides a representative example illustrating ligation accompanied by a deletion and the presence of microhomology. Gray uppercase letters indicate the sequence deleted during ligation, whereas red uppercase letters indicate the region of microhomology. Three types of junctions were identified: direct ligation of the DNA ends (End-to-end-ligation type), ligation following partial deletion (Deletion type), and ligation following partial deletion with microhomology (Microhomology type). The numbers in parentheses indicate the number of clones exhibiting each junction type.

**Supplemental Figure 3 | Threshold determination using single-junction-type ecDNA.** (A) Read-length distribution of ecDNA-derived *ura4^+^* and chromosomal *lys1^+^* reads. Gray dashed lines indicate the expected size of a 19-copy tandem array of the *ura4^+^* amplicon. Read lengths were grouped into 250-bp bins and plotted at bin midpoints. (B) the schematic diagram of a1-4 ecDNA, single-junction-type ecDNA. The orange square represents a junction sequence newly generated by error-prone NHEJ-mediated ligation. Annotations indicate the number of valid reads used for the analysis. Table lists top 10 detected junctions, their relative frequencies among all detected junctions and percentages of read supporting each junction after outlier removal using a 95th-percentile read-length cutoff. Effective junctions (supported by >50% of total reads) are highlighted in pink background (see below). (C) Representative results of junction analysis of raw reads from the major peak. The read names, junction patterns, and lengths are indicated. (D) Nucleotide sequences spanning the o[2](-8, -8) and o[1](-8, -10) junctions are shown. A newly generated BsmFI restriction site is present only in o[2](-8, -8). (E) Southern blot analysis of BsmFI-digested total DNA from the indicated ecDNA strains, including a1-4, showing that the predominant ecDNA species in a1-4 contain only o[2](-8, -8) junctions. Single-junction type ecDNA strain a4-8 with end-to-end ligation was used as negative control. Based on this result, we defined effective junctions as those supported by more than 50% of the total reads. (F) Left, read-length distribution of *ura4^+^* reads was analyzed using an transformant carrying an ARS-containing *ura4^+^* plasmid (pTAS-33). Right, read-length distribution of *ura4^+^* reads obtained from an ARS-containing *ura4^+^* plasmid before transformation, whose nanopore sequencing was performed by Plasmidsaurus. A distinct major peak corresponding to the dimeric plasmid length was detected in *Sch. pombe*, demonstrating that major peaks in the read-length distribution of *ura4^+^* reads can reflect the sizes of *ura4^+^* episomes in the cell. (See the Discussion for an explanation of the dimerization). In the junction notation, the prefix “o” denotes an overlap between the 3′ end of one BLASTN hit and the 5′ end of the next, whereas “d” denotes disjoint BLASTN hits. The number in square brackets specifies the overlap or gap length (bp). The first and second numbers in parentheses indicate the numbers of base pairs deleted from the 3′ end of the preceding hit and the 5′ end of the subsequent hit, respectively.

**Supplemental Figure 4 | Additional examples of single-junction-type ecDNAs** Shown are the read-length distributions and structures of additional two single-junction-type ecDNAs, a4-8 and a2-6. Left, read-length distribution of ecDNA-derived *ura4^+^* and chromosomal *lys1^+^* reads. Gray dashed lines indicate the expected sizes corresponding to the integer multiples of the *ura4* amplicon length indicated in the figure. Read lengths were grouped into 250-bp bins and plotted at bin midpoints. Top right, the table lists the 10 most frequently detected junctions, their relative frequencies among all detected junctions, and the percentages of reads supporting each junction after outlier removal using a 95th-percentile filter. Bottom right, schematic diagram of a4-8 and a2-6 ecDNA at lengths corresponding to the respective major peaks Each colored square represents a distinct junction. Annotations indicate the junction count of the assembly, the number of valid reads used for reconstruction, and the number of reads supporting the reconstructed structure. Outliers (a4-8) and two major peaks (a2-6) can be observed.

**Supplemental Figure 5 | Multi-junction-type ecDNAs exhibit recurring junction sequences without a fixed junction pattern** (A) Two additional representative dual-junction-type ecDNAs and (B) one quadruple-junction-type ecDNA. Left, read-length distribution of ecDNA-derived *ura4^+^* and chromosomal *lys1^+^* reads. Gray dashed lines indicate the expected sizes corresponding to the integer multiples of the *ura4* amplicon length indicated in the figure. Read lengths were grouped into 250-bp bins and plotted at bin midpoints. Top right, the table lists the 10 most frequently detected junctions, their relative frequencies among all detected junctions, and the percentages of reads supporting each junction after outlier removal using a 95th-percentile filter. Bottom right, schematic diagrams of the best assemblies of each ecDNA at lengths corresponding to the respective major peaks. Each colored square represents a distinct junction. Annotations indicate the junction count of the assembly, the number of valid reads used for reconstruction, and the number of reads supporting the reconstructed structure. In the junction notation, the prefix “o” denotes an overlap between the 3′ end of one BLASTN hit and the 5′ end of the next, whereas “d” denotes disjoint BLASTN hits. The number in square brackets specifies the overlap or gap length (bp). The first and second numbers in parentheses indicate the numbers of base pairs deleted from the 3′ end of the preceding hit and the 5′ end of the subsequent hit, respectively. No prefix indicates adjacent hits with neither overlap nor gap.

**Supplemental Figure 6 | Establishment of an automated image-analysis pipeline for ecDNA foci in fission yeast** (A) Diagram of the image acquisition and analysis workflow. Multi-channel Z-stacks were acquired on an epifluorescence microscope and maximum intensity projections generated for each channel. Examples of segmented cells and nuclei and detected fluorescent foci are shown. Image processing steps are listed. (B) Representative image showing cell and nuclear segmentation of a field of cells, and their overlay. Empty cells (no matching nucleus) and orphan nuclei (no enclosing cell) were discarded. Scale bar = 10 μm. (C) Representative image of GFP foci detection on the same field of cells as in (B). Foci not belonging to any cell were discarded. (D) Histograms illustrating filtering of true fluorescent foci for both GFP and mRFP. For GFP, foci with intensity (log10) above the 90^th^ percentile of the distribution in the control strain (GFP+, no foci) were considered real spots. For mRFP, foci with intensity (log10) above the 20^th^ percentile of the distribution in the control strain (RFP+) were considered real spots. (E) Stacked bar plot illustrating changes in nuclear vs cytoplasmic spot assignment as a function of nuclear dilation. The fraction of foci assigned to the nucleus increases with nuclear dilation up to 10-15 pixels, after which it plateaus. Nuclear masks were dilated by 15 pixels before nuclear vs cytoplasmic assignment.

**Supplemental Figure 7 | Other examples of the three subtypes of HSR-like structures.** Other examples of the three subtypes of HSR-like structures observed in HSR-type transformants. (A) Tandem-repeat subtype. (B) Complex-rearrangement subtype. (C) Opposing-tandem subtypes. The potentially functional *ura4^+^* ORF with an intact reading frame is shown as a purple arrow, and the 8-mer *lacO* array is shown as a cluster of vertical lines. The entire transformed fragment, containing an inside-out *ura4^+^* gene and 8-mer *lacO* array, is illustrated in the inset. BLASTN hits to this introduced fragment are also shown as light gray arrows below each structure. Numbers above the light gray arrows indicate the corresponding regions of the original sequence. For BLASTN hits located on the minus strand, the numbers above the light gray arrows are shown in square brackets with a minus prefix. At the junctions between BLASTN hits, the number of base pair deleted from the ends of each original fragment is indicated in parentheses. The prefix “o” denotes an overlap between consecutive BLASTN hits, whereas “d” denotes disjoint BLASTN hits. The number in square brackets indicates the length, in base pairs, of the overlap or a gap between consecutive BLASTN hits. The prefix “t” and “h” before parentheses indicate tail-to-tail and head-to-head junctions, respectively. At each integration site, the number of base pairs lost during integration and the presence and length of microhomology (MH) are indicated, where applicable.

**Supplemental Figure 8 | Deep sequencing of strain containing ecDNA** (A) Panels from Figures S3A and S3B are reproduced here for ease of comparison. (B) Analysis of the same strain, a1-4, at approximately fourfold greater sequencing depth. A total of 2,500 Mb of total DNA was sequenced, yielding an average genome-wide coverage of approximately 180×. Note that the longest outlier read was 65,819 bp, corresponding to 38 copies of the 1751 bp *ura4⁺* fragment. (C) BLASTN analysis of the longest outlier read using the introduced *ura4^+^* amplicon as a query. Gray arrows represent amplicon, indicating that this outlier consists of *ura4^+^* tandem repeats. (D) Genome-wide coverage tracks of all reads (top), split reads (middle), and split reads containing *ura4*⁺ (bottom), visualized using IGV. Note that read coverage is displayed on a logarithmic scale in all three tracks to facilitate visualization of split reads. Although split reads likely arising from sequencing artifacts and repetitive DNA elements were detected across the genome, no split reads indicative of *ura4*⁺ integration were detected, suggesting that no *ura4*⁺ ecDNA sequences were integrated into the chromosomal DNA.

**Supplemental Figure 9 | Long outlier reads share junction sequences and exhibit junction patterns similar to those of major ecDNA species** Read-length distributions of ecDNA-derived *ura4*⁺ reads and results of junction sequence analysis of raw reads corresponding to the major peaks and outliers are shown for two multi-junction-type ecDNAs, (A) a2-11 and (B) a2-5. Gray dashed lines indicate the expected sizes corresponding to the integer multiples of the *ura4* amplicon length indicated in the figure. In the junction notation, the prefix “o” denotes an overlap between the 3′ end of one BLASTN hit and the 5′ end of the next, whereas “d” denotes disjoint BLASTN hits. The number in square brackets specifies the overlap or gap length (bp). No prefix indicates adjacent hits with neither overlap nor gap. Note that recombination between *ura4*⁺ ecDNA molecules can occur at different positions, potentially altering the junction pattern rather than resulting in simple doubling of the existing structure.

**Supplemental Figure 10 | GC-content distribution of amplicons used** GC content profiles were generated using SnapGene.

**Supplemental Figure 11 | Attempts to generate ecDNA in *S. cerevisiae* by introducing an amplicon.** (A) The BY4741 strain, which lacks sequences homologous to the *URA3* amplicon, was transformed with 1 µg of either a *URA3* PCR fragment amplified from FY4 gDNA or the YRp10 plasmid, which contains the *URA3* marker and an ARS element. Representative images of SC-uracil plates (SC-Ura) are shown, onto which the indicated numbers of transformed cells were spread and incubated at 30℃ for 3 days. The resulting microcolonies derived from *URA3* transformation was unable to proliferate after restreaking (data not shown). (B) The BY4741 strain, which lacks sequences homologous to the *spHIS5* amplicon, was transformed with 1 µg of an *spHIS5* PCR fragment amplified from plasmid pLP402. BY4741 carries the *his3Δ1* mutation, which can be complemented by *spHIS5*, thereby allowing transformants to be selected on synthetic complete medium lacking histidine (SC–His). Representative images of colonies formed on SC–His plates after incubation at 30 °C for 3 days are shown. Results from a parallel transformation using a mock PCR reaction performed without primers and from an untransformed sample are also shown as negative controls. (C) Left, diagram of the experimental scheme for conventional PCR and iPCR to amplify *spHIS5*. Arrowheads indicate the position or primers. Right, image of agarose gel electrophoresis with (top) iPCR and (bottom) conventional PCR. (D) Sanger sequencing of iPCR products revealed that band a has an insertion of a CEN/ARS element probably derived from template plasmid pLP402, and that bands b-e contain 162-474 bp AC-rich insertions resembling the complementary telomeric sequence (TG_1-3_ repeat) at the junction site between 3’ and 5’ end of *spHIS5*. Note that a partial loss of the ends of *spHIS5* explains why conventional PCR failed to efficiently amplify *spHIS5* fragment using conventional primers in these clones.

## Supplemental videos

**Supplemental Video 1 | Time-lapse live-cell imaging of ecDNA inheritance.** Cells carrying *ura4⁺* ecDNA containing *lacO* arrays and expressing GFP(A206K)-LacI-NLS (green) and histone H3 (Hht1)-mRFP (red) were imaged every 5 min for 20 h. Red indicates histone H3, whereas green or yellow indicates ecDNA foci. Note that ecDNA appears to float on the nuclear surface.

**Supplemental Video 2 | Lagging ecDNA during mitosis leads to micronucleation in fission yeast.** Live-cell imaging of cells carrying *ura4⁺* ecDNA containing *lacO* arrays and expressing GFP(A206K)-LacI-NLS and histone H3 (*HHT1*)-mRFP, acquired at 2-min intervals. Red indicates histone H3, whereas green or yellow indicates ecDNA foci.

