## Supplemental Figures for "Expanding ecDNA biology beyond cancer: ecDNA-associated micronucleation in yeast"

### Figure S1

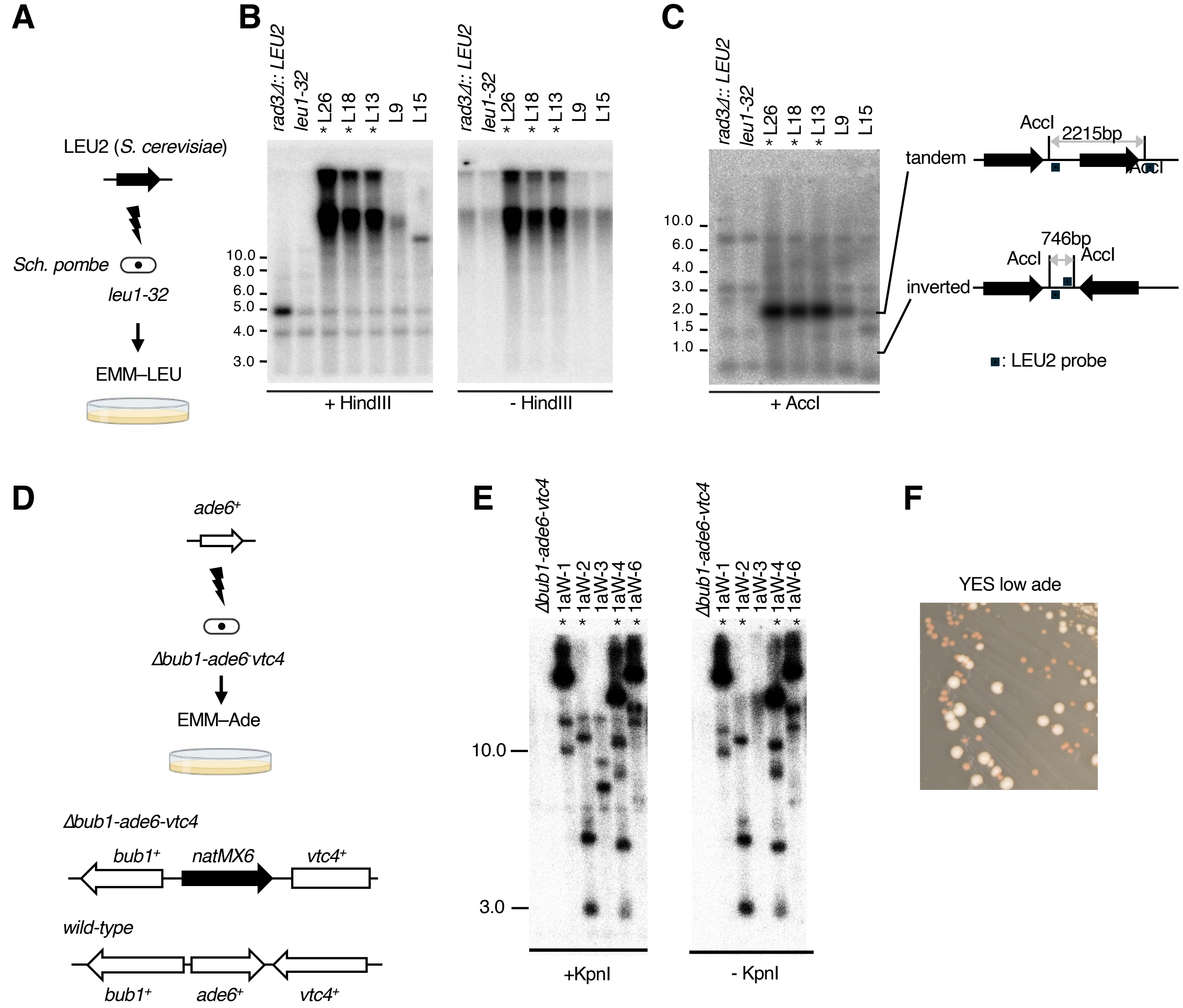

A
LEU2 (S. cerevisiae)
Sch. pombe
leu1-32
EMM–LEU
B
rad3Δ:: LEU2
leu1-32
* L26
* L18
* L13
L9
L15
10.0
8.0
6.0
5.0
4.0
3.0
+ HindIII
rad3Δ:: LEU2
leu1-32
* L26
* L18
* L13
L9
L15
- HindIII
C
rad3Δ:: LEU2
leu1-32
* L26
* L18
* L13
L9
L15
10.0
6.0
4.0
3.0
2.0
1.5
1.0
+ AccI
tandem
AccI
2215bp
AccI
inverted
746bp
AccI
AccI
: LEU2 probe
D
$ade6^+$
$Δbub1-ade6^-vtc4$
EMM–Ade
Δbub1-ade6-vtc4
$bub1^+$
natMX6
$vtc4^+$
wild-type
$bub1^+$
$ade6^+$
$vtc4^+$
E
Δbub1-ade6-vtc4
* 1aW-1
* 1aW-2
1aW-3
* 1aW-4
* 1aW-6
10.0
3.0
+KpnI
Δbub1-ade6-vtc4
* 1aW-1
* 1aW-2
1aW-3
* 1aW-4
* 1aW-6
- KpnI
F
YES low ade

### Figure S2

**A**

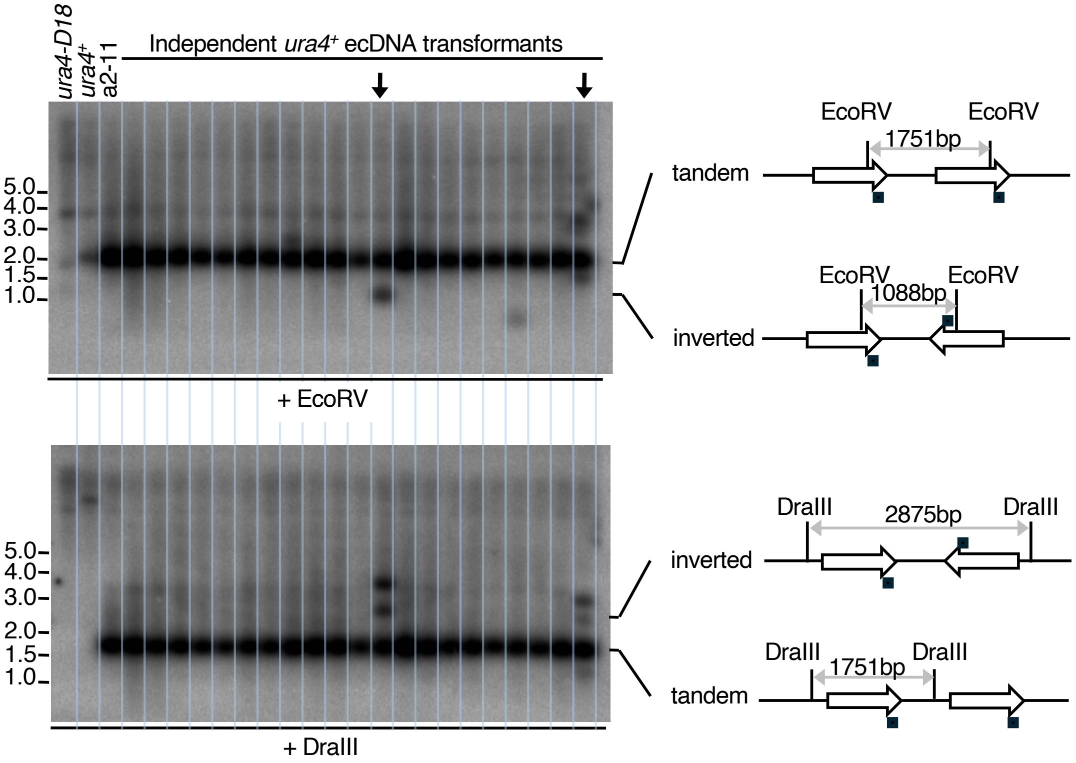


**B**

#### Example

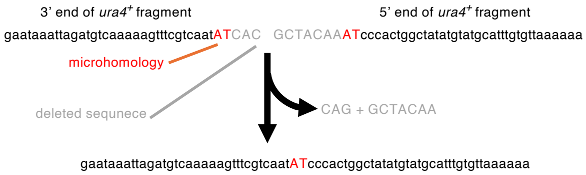


#### End-to-end-ligation

(x3) gaataaattagatgtcaaaaagtttcgtcaatatcac gctacaaatcccactggctatatgtatgcatttgtgttaaaaaa

#### Deletion

(x2) gaataaattagatgtcaaaaagtttcgtcaatatcac **GC**tacaaatcccactggctatatgtatgcatttgtgttaaaaa

(x1) gaataaattagatgtcaaaaagtttcgtcaat**ATCAC** gctacaaatcccactggctatatgtatgcatttgtgttaaaaa

(x1) gaataaattagatgtcaaaaagtttcgtcaatatcac **GCTAC**aaatcccactggctatatgtatgcatttgtgttaaaaa

(x1) gaataaattagatgtcaaaaagtttcgt**CAATATCAC** **GC**tacaaatcccactggctatatgtatgcatttgtgttaaaaa

#### Microhomology

(x1) gaataaattagatgtcaaaaagtttcgtca**ATATCAC** **GCTACAAAT**cccactggctatatgtatgcatttgtgttaaaaa

(x1) gaataaattagatgtcaaaaagtttcgtcaatatc**AC** **GCTAC**aaatcccactggctatatgtatgcatttgtgttaaaaa

(x1) gaataaattagatgtcaaaaagtttcgtcaa**TATCAC** **GCTA**caaatcccactggctatatgtatgcatttgtgttaaaaa

(x1) gaataaattagatgtcaaaaagtttcg**TCAATATCAC** **GCTACAAATC**ccactggctatatgtatgcatttgtgttaaaaa

### Figure S3

**A**

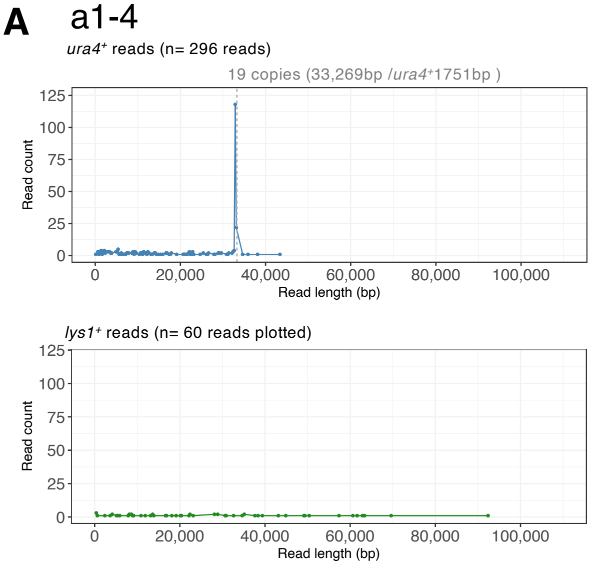


**B**

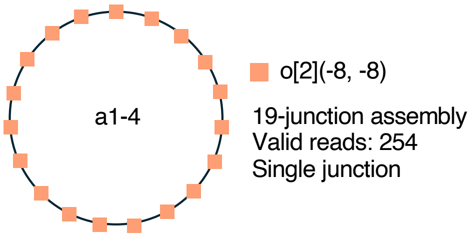


| Top 10 junctions | Counts (% of total junction) | Supporting reads (% of total reads after prefilter) |
| --- | --- | --- |
| o[2](-8, -8) | 2399 (64.2%) | 266 (94.0%) |
| o[1](-8, -10) | 427 (11.4%) | 129 (45.6%) |
| d[1](-12, -8) | 236 (6.3%) | 98 (34.6%) |
| d[5](-12, -12) | 72 (1.9%) | 48 (17.0%) |
| d[2](-11, -8) | 31 (0.8%) | 29 (10.2%) |
| d[3](-13, -8) | 26 (0.7%) | 24 (8.5%) |
| d[8](-12, -14) | 23 (0.6%) | 21 (7.4%) |
| d[3](-14, -10) | 23 (0.6%) | 22 (7.8%) |
| d[7](-12, -14) | 22 (0.6%) | 16 (5.7%) |
| d[3](-11, -10) | 21 (0.6%) | 20 (7.1%) |

**C**

| ef180a15-edc9-4705-b288-e4934521d4f0 | c84123c4-538f-4865-be28-0aece5892445 | 2ce82cc7-1a25-42df-badd-3954feed58ca |
| --- | --- | --- |
| o[2](-8 , -8) | o[2](-8 , -8) | d[1](-12 , -8) |
| o[2](-8 , -8) | o[1](-8 , -10) | o[2](-8 , -8) |
| o[2](-8 , -8) | o[2](-8 , -8) | o[2](-8 , -8) |
| o[2](-8 , -8) | o[2](-8 , -8) | o[2](-8 , -8) |
| o[2](-8 , -8) | o[2](-8 , -8) | d[1](-12 , -8) |
| o[2](-8 , -8) | d[3](-12 , -8) | o[2](-8 , -8) |
| o[2](-8 , -8) | o[2](-8 , -8) | o[2](-8 , -8) |
| o[2](-8 , -8) | o[1](-8 , -10) | o[2](-8 , -8) |
| o[2](-8 , -8) | o[2](-8 , -8) | o[2](-8 , -8) |
| o[2](-8 , -8) | o[1](-8 , -10) | o[2](-8 , -8) |
| o[2](-8 , -8) | o[2](-8 , -8) | o[2](-8 , -8) |
| o[2](-8 , -8) | o[2](-8 , -8) | d[7](-18 , -11) |
| o[2](-8 , -8) | o[2](-8 , -8) | o[2](-8 , -8) |
| o[2](-8 , -8) | o[2](-8 , -8) | o[2](-8 , -8) |
| d[1](-12 , -8) | o[2](-8 , -8) | d[12](-12 , -19) |
| o[2](-8 , -8) | o[2](-8 , -8) | o[2](-8 , -8) |
| o[2](-8 , -8) | o[1](-8 , -10) | o[2](-8 , -8) |
| o[2](-8 , -8) | o[2](-8 , -8) | o[2](-8 , -8) |
| o[2](-8 , -8) | o[2](-8 , -8) | o[2](-8 , -8) |
| 33018bp | 33023bp | 33125bp |

**D**

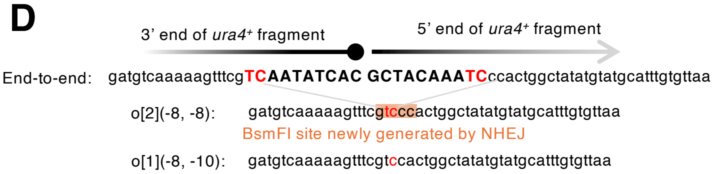


**E**

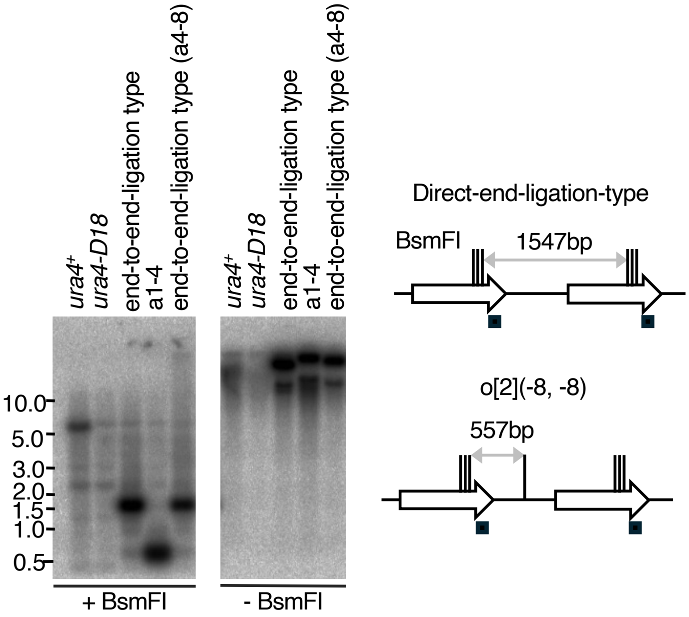


**F**

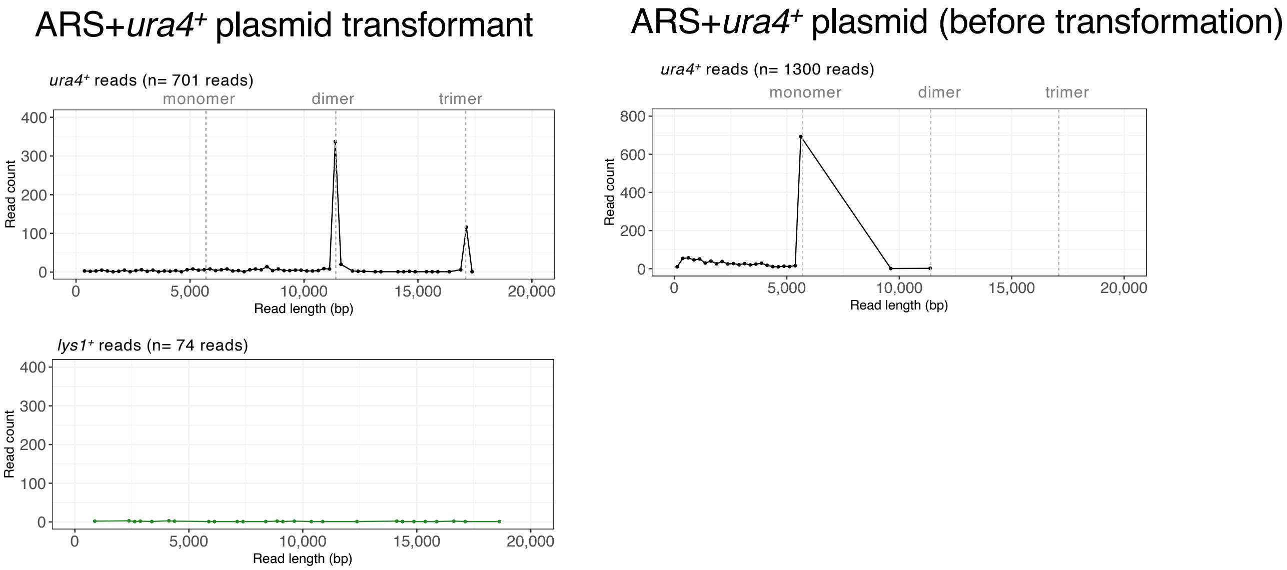

### Figure S4

## a4-8

*ura4*$^+$ reads (n= 160 reads, before prefilter)

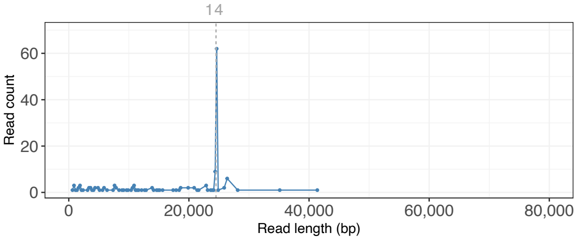


*lys1*$^+$ reads (n= 115 reads plotted)

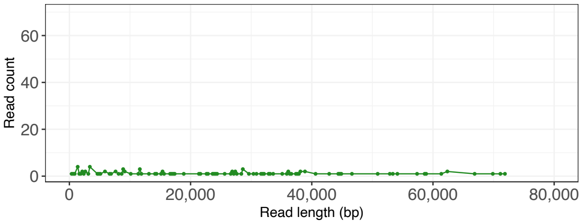


| Top 10 junctions | Counts (% of total junction) | Supporting reads (% of total reads) |
| --- | --- | --- |
| (0, 0) | 1411 (91.3%) | 151 (100.0%) |
| d[2](-2, 0) | 8 (0.5%) | 8 (5.3%) |
| d[4](0, -3) | 8 (0.5%) | 7 (4.6%) |
| d[4](0, -1) | 8 (0.5%) | 6 (4.0%) |
| o[1](0, -1) | 7 (0.5%) | 6 (4.0%) |
| d[6](-7, 0) | 6 (0.4%) | 6 (4.0%) |
| d[5](0, -6) | 6 (0.4%) | 6 (4.0% ) |
| d[1](-1, 0) | 4 (0.3%) | 4 (2.6%) |
| d[3](-3, 0) | 3 (0.2%) | 3 (2.0%) |
| (-2, 0) | 3 (0.2%) | 3 (2.0%) |

14-junction assembly
Valid reads: 141
Single junction

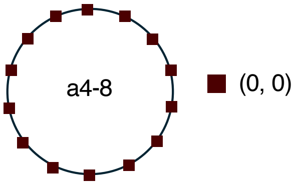


## a2-6

*ura4*$^+$ reads (n= 175 reads, before prefilter)

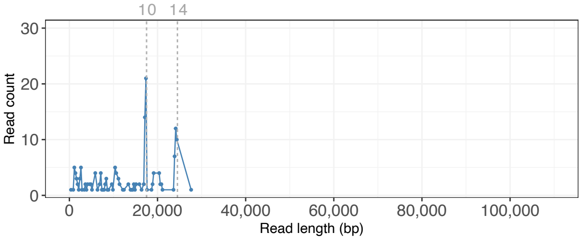


*lys1*$^+$ reads (n= 91 reads plotted)

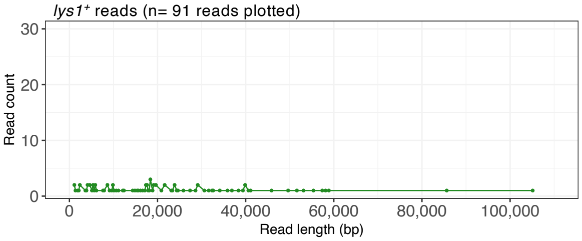


| Top 10 junctions | Counts (% of total junction) | Supporting reads (% of total reads) |
| --- | --- | --- |
| o[5](-2, -5) | 664 (51.2%) | 145 (89.0%) |
| o[3](-6, -4) | 195 (15.0%) | 78 (47.9%) |
| o[7](-2, -4) | 60 (4.6%) | 37 (22.7%) |
| o[3](-5, -6) | 27 (2.1%) | 22 (13.5%) |
| d[2](-5, -12) | 23 (1.8%) | 17 (10.4%) |
| d[3](-5, -12) | 15 (1.2%) | 13 (8.0%) |
| d[4](-6, -12) | 13 (1.0%) | 10 (6.1%) |
| d[4](-11, -5) | 8 (0.6%) | 8 (4.9%) |
| d[1](-12, 0) | 8 (0.6%) | 8 (4.9%) |
| d[8](-17, -5) | 8 (0.6%) | 7 (4.3%) |

14-junction assembly
Valid reads: 135
Single junction

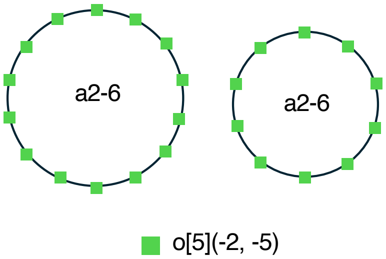

### Figure S5

## A

### a1-8

*ura4*$^+$ reads (n= 489 reads, before prefilter)

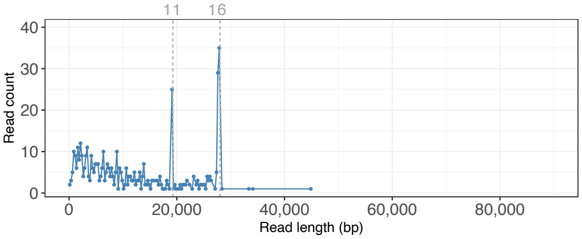


*lys1*$^+$ reads (n= 289 reads)

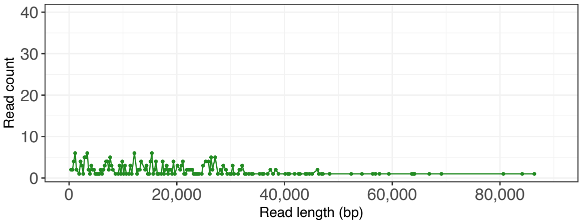


| Top 10 junctions | Counts (% of total junction) | Supporting reads (% of total reads) |
| --- | --- | --- |
| o[3](-6, -4) | 1986 (58.8%) | 419 (92.9%) |
| (-8, 0) | 345 (10.2%) | 229 (50.8%) |
| o[3](-5, -6) | 96 (2.8%) | 78 (17.3%) |
| d[1](-9, 0) | 84 (2.5%) | 79 (17.5%) |
| o[4](-5, -4) | 44 (1.3%) | 35 (7.8%) |
| d[4](-11, 0) | 44 (1.3%) | 41 (9.1%) |
| d[9](-11, -12) | 28 (0.8%) | 28 (6.2%) |
| d[5](-11, -6) | 27 (0.8%) | 24 (5.3%) |
| d[2](-5, -12) | 27 (0.8%) | 24 (5.3%) |
| d[3](-12, 0) | 20 (0.6%) | 20 (4.4%) |

16-junction assembly
Valid reads: 380
Supporting reads: 375/380 (99%)

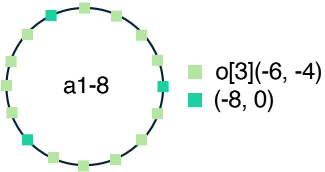


11-junction assembly
Valid reads: 380
Supporting reads: 353/380 (93%)

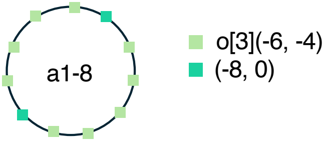


### a4-3

*ura4*$^+$ reads (n= 664 reads, before prefilter)

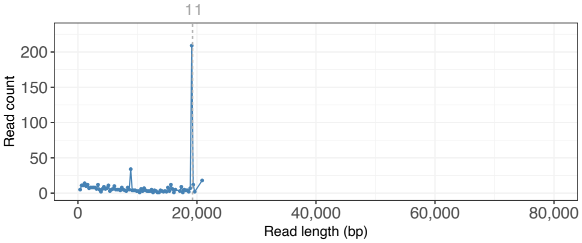


*lys1*$^+$ reads (n= 244 reads plotted)

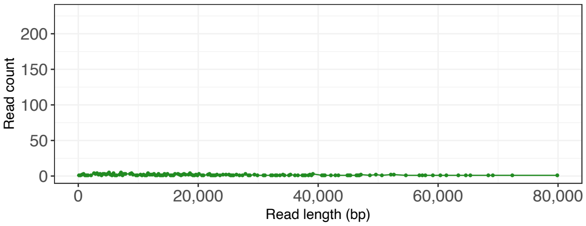


| Top 10 junctions | Counts (% of total junction) | Supporting reads (% of total reads) |
| --- | --- | --- |
| o[1] (-8, -1) | 1942 (46.2%) | 549 (91.2%) |
| o[3] (0, -11) | 1846 (43.9%) | 560 (93.0%) |
| d[2] (-12, -1) | 43 (1.0%) | 41 (6.8%) |
| d[3] (-11, -1) | 27 (0.6%) | 27 (4.5%) |
| d[2] (-8, -3) | 25 (0.6%) | 25 (4.2%) |
| d[5] (-12, -3) | 20 (0.5%) | 18 (3.0%) |
| d[1] (-9, -1) | 13 (0.3%) | 13 (2.2%) |
| d[2] (-9, -3) | 12 (0.3%) | 12 (2.0%) |
| d[3] (-12, -1) | 11 (0.3%) | 11 (1.8%) |
| d[1] (-9, -2) | 9 (0.2%) | 9 (1.5%) |

11-junction assembly
Valid reads: 534
Supporting reads: 493/534 (92%)

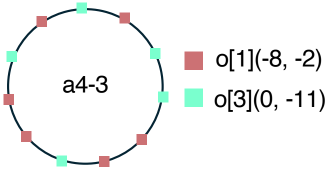


## B

### a2-5

*ura4*$^+$ reads (n= 190 reads, before prefilter)

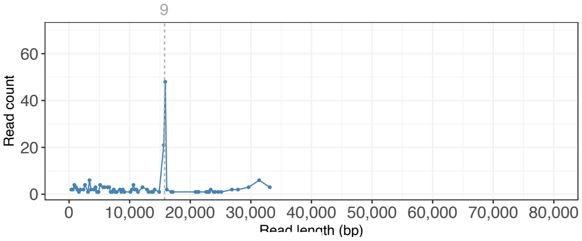


*lys1*$^+$ reads (n= 232 reads)

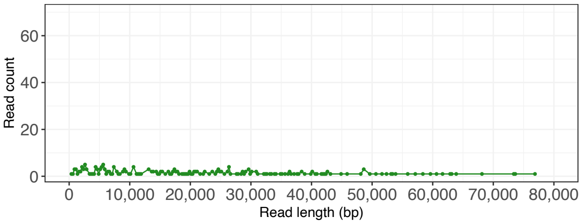


| Top 10 junctions | Counts (% of total junction) | Supporting reads (% of total reads) |
| --- | --- | --- |
| o[1](-8, -1) | 389 (32.4%) | 144 (84.7%) |
| o[2](-4, -2) | 256 (21.3%) | 139 (81.8%) |
| (-1, -2) | 223 (18.6%) | 137 (80.6%) |
| (0, -1) | 143 (11.9%) | 119 (70.0%) |
| d[3](-11, -1) | 13 (1.1%) | 13 (7.6%) |
| d[2](-12, -1) | 10 (0.8%) | 10 (5.9%) |
| d[2](-9, -3) | 8 (0.7%) | 8 (4.7%) |
| d[5](-12, -3) | 5 (0.4%) | 5 (2.9%) |
| d[7](-11, -2) | 5 (0.4%) | 5 (2.9%) |
| d[4](-11, -1) | 5 (0.4%) | 5 (2.9%) |

9-junction assembly
Valid reads: 153
Supporting reads: 133/153 (87%)

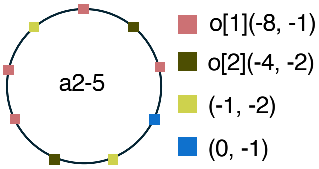

### Figure S6

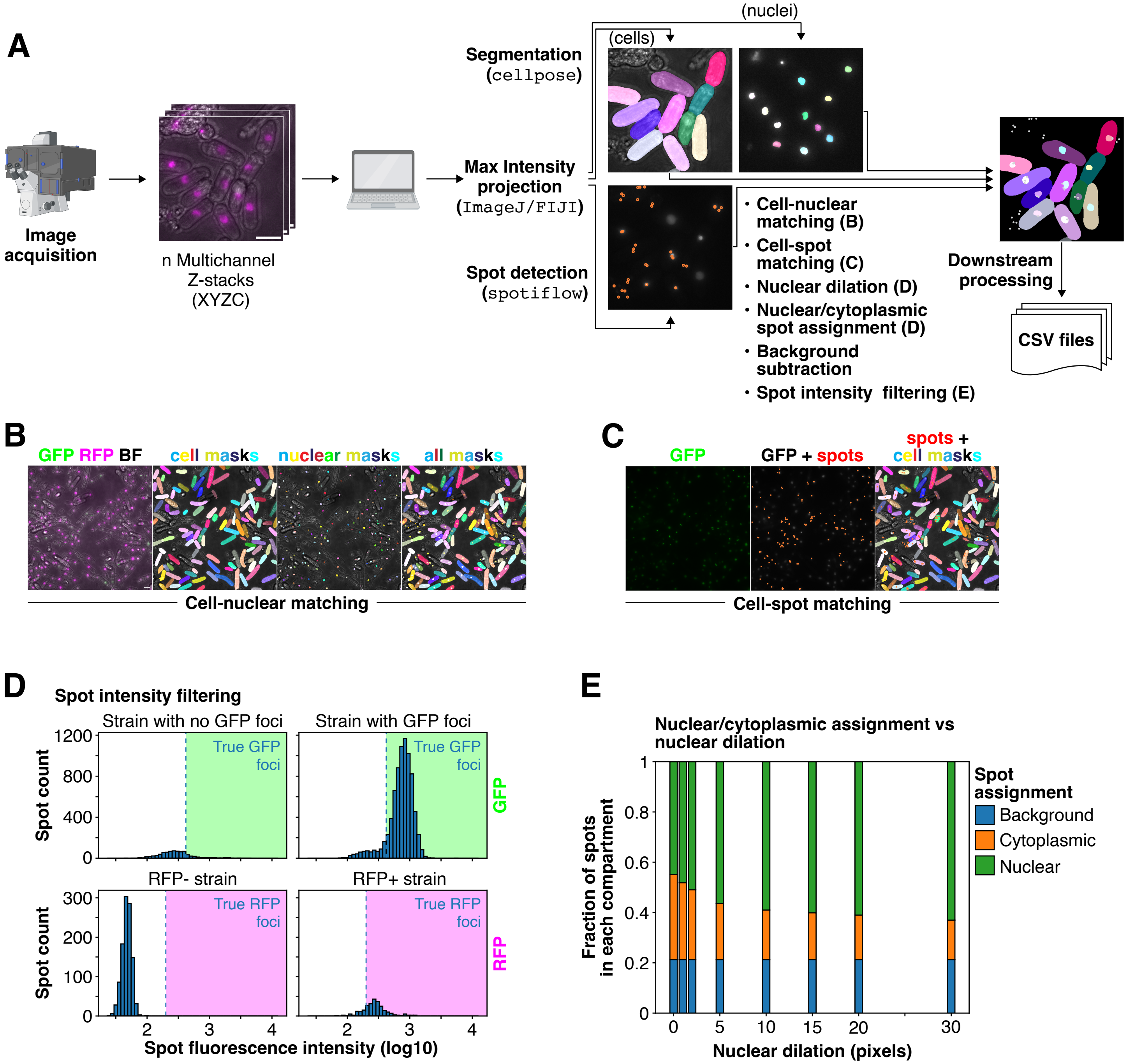


A
Image acquisition
n Multichannel Z-stacks (XYZC)
Max Intensity projection (ImageJ/FIJI)
Segmentation (cellpose)
(cells)
(nuclei)
Spot detection (spotiflow)
• Cell-nuclear matching (B)
• Cell-spot matching (C)
• Nuclear dilation (D)
• Nuclear/cytoplasmic spot assignment (D)
• Background subtraction
• Spot intensity filtering (E)
Downstream processing
CSV files
B
GFP RFP BF
cell masks
nuclear masks
all masks
Cell-nuclear matching
C
GFP
GFP + spots
spots + cell masks
Cell-spot matching
D
Spot intensity filtering
Strain with no GFP foci
Strain with GFP foci
True GFP foci
True GFP foci
GFP
Spot count
0 400 800 1200
RFP- strain
RFP+ strain
True RFP foci
True RFP foci
RFP
Spot count
0 100 200 300
2 3 4
2 3 4
Spot fluorescence intensity (log10)
E
Nuclear/cytoplasmic assignment vs nuclear dilation
Fraction of spots in each compartment
0 0.2 0.4 0.6 0.8 1
0 5 10 15 20 30
Nuclear dilation (pixels)
Spot assignment
Background
Cytoplasmic
Nuclear

### Figure S7

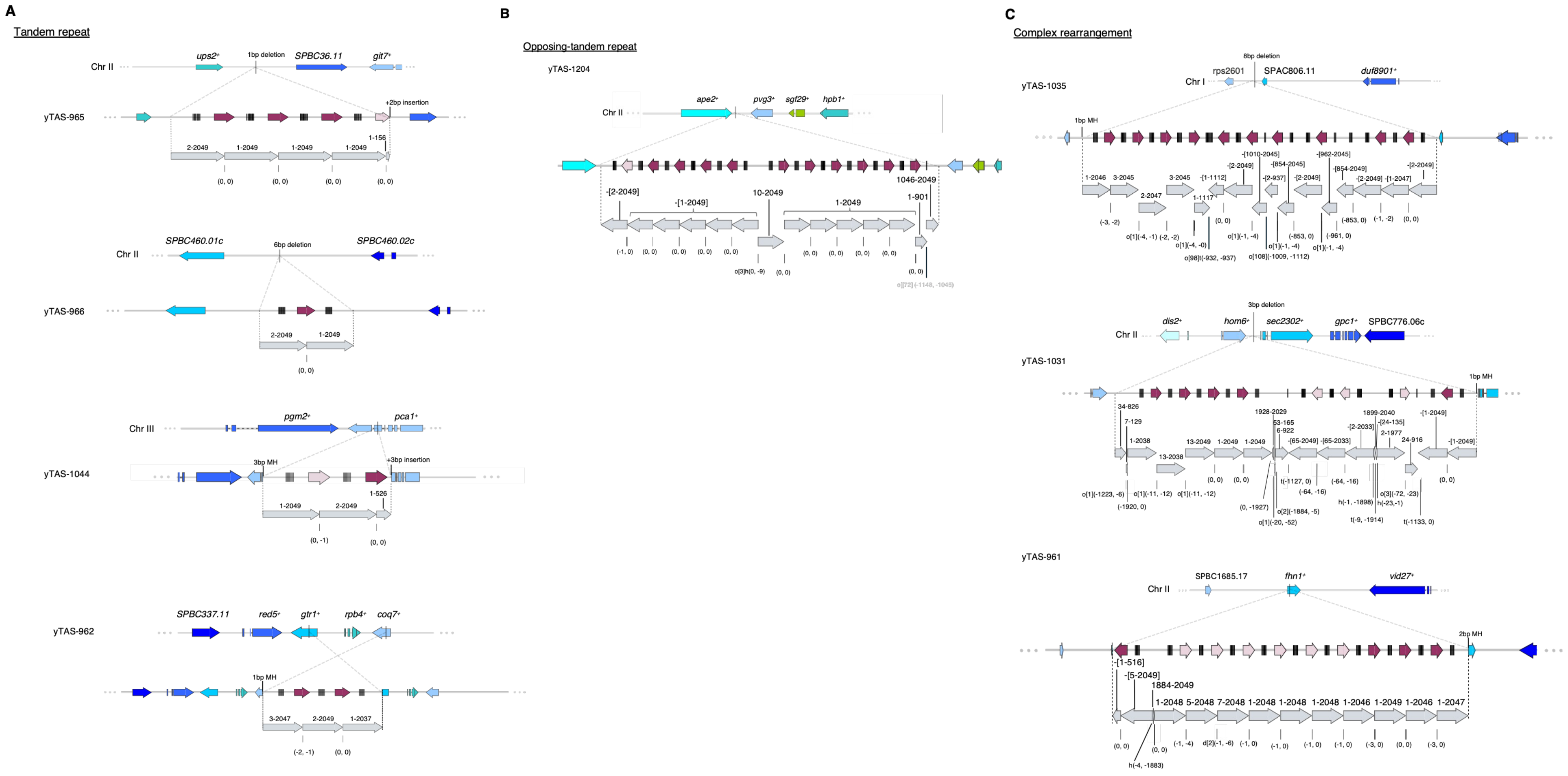

A
Tandem repeat
Chr II
ups2+
1bp deletion
SPBC36.11
git7+
yTAS-965
+2bp insertion
2-2049
1-2049
1-2049
1-2049
1-156
(0, 0)
(0, 0)
(0, 0)
(0, 0)
Chr II
SPBC460.01c
6bp deletion
SPBC460.02c
yTAS-966
2-2049
1-2049
(0, 0)
Chr III
pgm2+
pca1+
yTAS-1044
3bp MH
+3bp insertion
1-2049
2-2049
1-526
(0, -1)
(0, 0)
yTAS-962
SPBC337.11
red5+
gtr1+
rpb4+
coq7+
1bp MH
3-2047
2-2049
1-2037
(-2, -1)
(0, 0)
B
Opposing-tandem repeat
yTAS-1204
Chr II
ape2+
pvg3+
sgf29+
hpb1+
-[2-2049]
-[1-2049]
10-2049
1-2049
1-901
1046-2049
(-1, 0)
(0, 0)
(0, 0)
(0, 0)
(0, 0)
o[3]h(0, -9)
(0, 0)
(0, 0)
(0, 0)
(0, 0)
(0, 0)
(0, 0)
o[[72] (-1148, -1045)
C
Complex rearrangement
yTAS-1035
Chr I
rps2601
8bp deletion
SPAC806.11
duf8901+
1bp MH
1-2046
3-2045
2-2047
3-2045
1-1117
-[1-1112]
-[2-2049]
-[1010-2045]
-[2-937]
-[854-2045]
-[2-2049]
-[962-2045]
-[854-2049]
-[2-2049]
-[1-2047]
-[2-2049]
(-3, -2)
o[1](-4, -1)
(-2, -2)
o[1](-4, -0)
o[98]t(-932, -937)
(0, 0)
o[1](-1, -4)
o[108](-1009, -1112)
o[1](-1, -4)
(-853, 0)
o[1](-1, -4)
(-961, 0)
(-853, 0)
(-1, -2)
(0, 0)
yTAS-1031
Chr II
dis2+
hom6+
3bp deletion
sec2302+
gpc1+
SPBC776.06c
1bp MH
34-826
7-129
1-2038
13-2038
13-2049
1-2049
1-2049
1928-2029
53-165
6-922
-[65-2049]
-[65-2033]
-[2-2033]
1899-2040
-[24-135]
2-1977
24-916
-[1-2049]
-[1-2049]
o[1](-1223, -6)
(-1920, 0)
o[1](-11, -12)
o[1](-11, -12)
(0, 0)
(0, 0)
(0, -1927)
o[1](-20, -52)
o[2](-1884, -5)
t(-1127, 0)
(-64, -16)
(-64, -16)
h(-1, -1898)
t(-9, -1914)
h(-23,-1)
o[3](-72, -23)
t(-1133, 0)
(0, 0)
yTAS-961
Chr II
SPBC1685.17
fhn1+
vid27+
2bp MH
-[1-516]
-[5-2049]
1884-2049
1-2048
5-2048
7-2048
1-2048
1-2048
1-2048
1-2046
1-2049
1-2046
1-2047
(0, 0)
h(-4, -1883)
(0, 0)
(-1, -4)
d[2](-1, -6)
(-1, 0)
(-1, 0)
(-1, 0)
(-1, 0)
(-3, 0)
(0, 0)
(-3, 0)

### Figure S8

## A a1-4

*ura4*$^{+}$ reads (n= 296 reads)

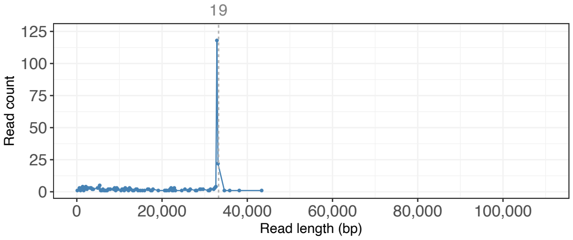


*lys1*$^{+}$ reads (n= 60 reads plotted)

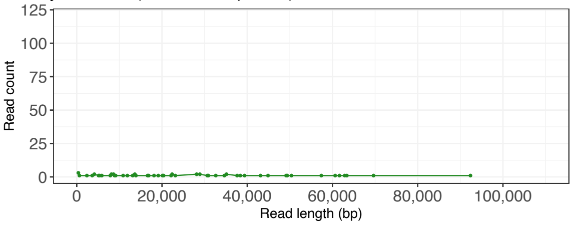


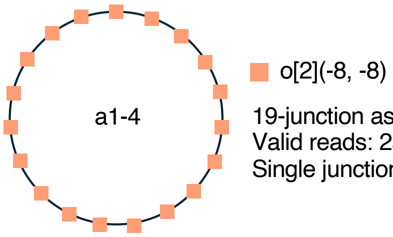


19-junction assembly
Valid reads: 254
Single junction

| Top 10 junctions | Counts (% of total junction) | Supporting reads (% of total reads) |
| --- | --- | --- |
| o[2](-8, -8) | 2399 (64.2%) | 266 (94.0%) |
| o[1](-8, -10) | 427 (11.4%) | 129 (45.6%) |
| d[1](-12, -8) | 236 (6.3%) | 98 (34.6%) |
| d[5](-12, -12) | 72 (1.9%) | 48 (17.0%) |
| d[2](-11, -8) | 31 (0.8%) | 29 (10.2%) |
| d[3](-13, -8) | 26 (0.7%) | 24 (8.5%) |
| d[8](-12, -14) | 23 (0.6%) | 21 (7.4%) |
| d[3](-14, -10) | 23 (0.6%) | 22 (7.8%) |
| d[7](-12, -14) | 22 (0.6%) | 16 (5.7%) |
| d[3](-11, -10) | 21 (0.6%) | 20 (7.1%) |

#### B a1-4 (Deep sequenced)

*ura4*$^{+}$ reads (n= 1254 reads)

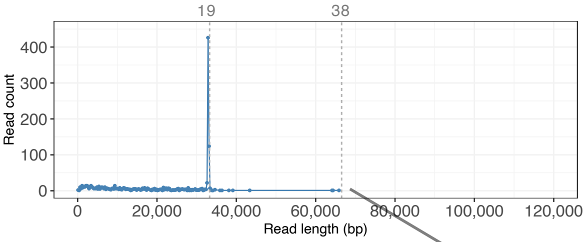


*lys1*$^{+}$ reads (n= 243 reads)

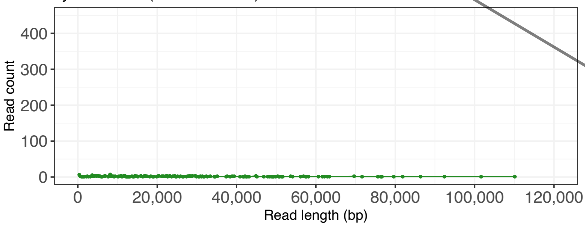


| Top 10 junctions | Counts (% of total junction) | Supporting reads (% of total reads) |
| --- | --- | --- |
| o[2](-8, -8) | 10538 (68.1%) | 1159 (96.6%) |
| o[1](-8, -10) | 1655 (10.7%) | 513 (42.8% ) |
| d[1](-12, -8) | 901 (5.8%) | 407 (33.9%) |
| d[5](-12, -12) | 252 (1.6%) | 180 (15.0%) |
| d[2](-11, -8) | 99 (0.6%) | 83 (6.9%) |
| (-8, -9) | 87 (0.6%) | 85 (7.1% ) |
| d[3](-13, -8) | 83 (0.5%) | 77 (6.4%) |
| d[2](-14, -8) | 79 (0.5%) | 69 (5.8%) |
| d[3](-14, -10) | 78 (0.5%) | 71 (5.9%) |
| d[3](-11, -10) | 71 (0.5%) | 68 (5.7% ) |

Valid reads: 1086

## C

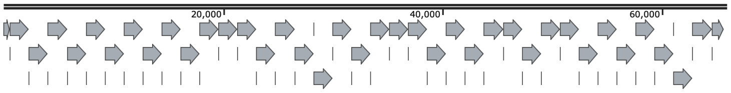


0a9f31c6-3b1f-47ce-8130-c295b7c82dee

65,819bp

## C

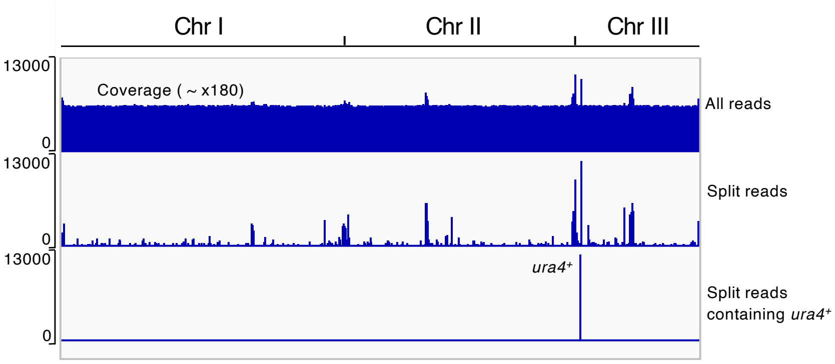

### Figure S9

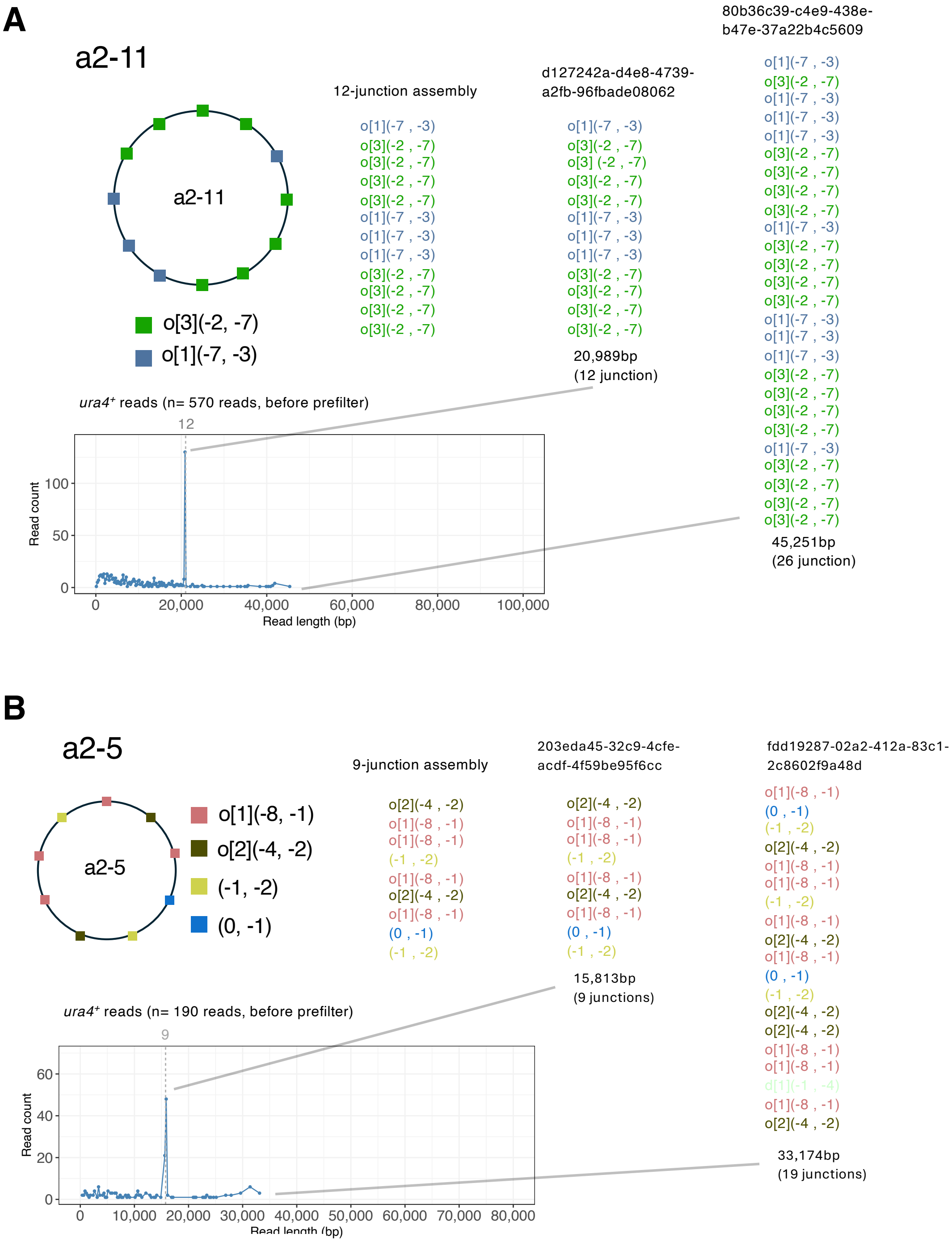

A
a2-11
a2-11
o[3](-2, -7)
o[1](-7, -3)

12-junction assembly
o[1](-7 , -3)
o[3](-2 , -7)
o[3](-2 , -7)
o[3](-2 , -7)
o[3](-2 , -7)
o[1](-7 , -3)
o[1](-7 , -3)
o[1](-7 , -3)
o[3](-2 , -7)
o[3](-2 , -7)
o[3](-2 , -7)
o[3](-2 , -7)

d127242a-d4e8-4739-a2fb-96fbade08062
o[1](-7 , -3)
o[3](-2 , -7)
o[3] (-2 , -7)
o[3](-2 , -7)
o[3](-2 , -7)
o[1](-7 , -3)
o[1](-7 , -3)
o[1](-7 , -3)
o[3](-2 , -7)
o[3](-2 , -7)
o[3](-2 , -7)
o[3](-2 , -7)
20,989bp
(12 junction)

80b36c39-c4e9-438e-b47e-37a22b4c5609
o[1](-7 , -3)
o[3](-2 , -7)
o[1](-7 , -3)
o[1](-7 , -3)
o[1](-7 , -3)
o[3](-2 , -7)
o[3](-2 , -7)
o[3](-2 , -7)
o[3](-2 , -7)
o[1](-7 , -3)
o[3](-2 , -7)
o[3](-2 , -7)
o[3](-2 , -7)
o[3](-2 , -7)
o[1](-7 , -3)
o[1](-7 , -3)
o[1](-7 , -3)
o[3](-2 , -7)
o[3](-2 , -7)
o[3](-2 , -7)
o[3](-2 , -7)
o[1](-7 , -3)
o[3](-2 , -7)
o[3](-2 , -7)
o[3](-2 , -7)
o[3](-2 , -7)
45,251bp
(26 junction)

*ura4*$^{+}$ reads (n= 570 reads, before prefilter)
12
Read count
0
50
100
0
20,000
40,000
60,000
80,000
100,000
Read length (bp)

B
a2-5
a2-5
o[1](-8, -1)
o[2](-4, -2)
(-1, -2)
(0, -1)

9-junction assembly
o[2](-4 , -2)
o[1](-8 , -1)
o[1](-8 , -1)
(-1 , -2)
o[1](-8 , -1)
o[2](-4 , -2)
o[1](-8 , -1)
(0 , -1)
(-1 , -2)

203eda45-32c9-4cfe-acdf-4f59be95f6cc
o[2](-4 , -2)
o[1](-8 , -1)
o[1](-8 , -1)
(-1 , -2)
o[1](-8 , -1)
o[2](-4 , -2)
o[1](-8 , -1)
(0 , -1)
(-1 , -2)
15,813bp
(9 junctions)

fdd19287-02a2-412a-83c1-2c8602f9a48d
o[1](-8 , -1)
(0 , -1)
(-1 , -2)
o[2](-4 , -2)
o[1](-8 , -1)
o[1](-8 , -1)
(-1 , -2)
o[1](-8 , -1)
o[2](-4 , -2)
o[1](-8 , -1)
(0 , -1)
(-1 , -2)
o[2](-4 , -2)
o[2](-4 , -2)
o[1](-8 , -1)
o[1](-8 , -1)
d[1](-1 , -4)
o[1](-8 , -1)
o[2](-4 , -2)
33,174bp
(19 junctions)

*ura4*$^{+}$ reads (n= 190 reads, before prefilter)
9
Read count
0
20
40
60
0
10,000
20,000
30,000
40,000
50,000
60,000
70,000
80,000
Read length (bp)

### Figure S10

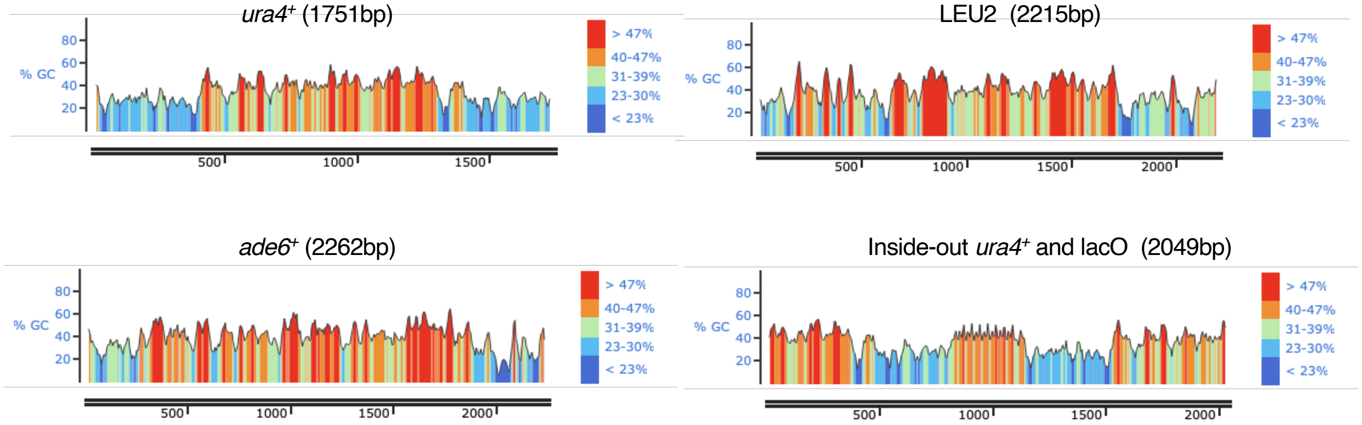

ura4+ (1751bp)
% GC
80
60
40
20
> 47%
40-47%
31-39%
23-30%
< 23%
500
1000
1500
LEU2 (2215bp)
% GC
80
60
40
20
> 47%
40-47%
31-39%
23-30%
< 23%
500
1000
1500
2000
ade6+ (2262bp)
% GC
80
60
40
20
> 47%
40-47%
31-39%
23-30%
< 23%
500
1000
1500
2000
Inside-out ura4+ and lacO (2049bp)
% GC
80
60
40
20
> 47%
40-47%
31-39%
23-30%
< 23%
500
1000
1500
2000

### Figure S11

**A**

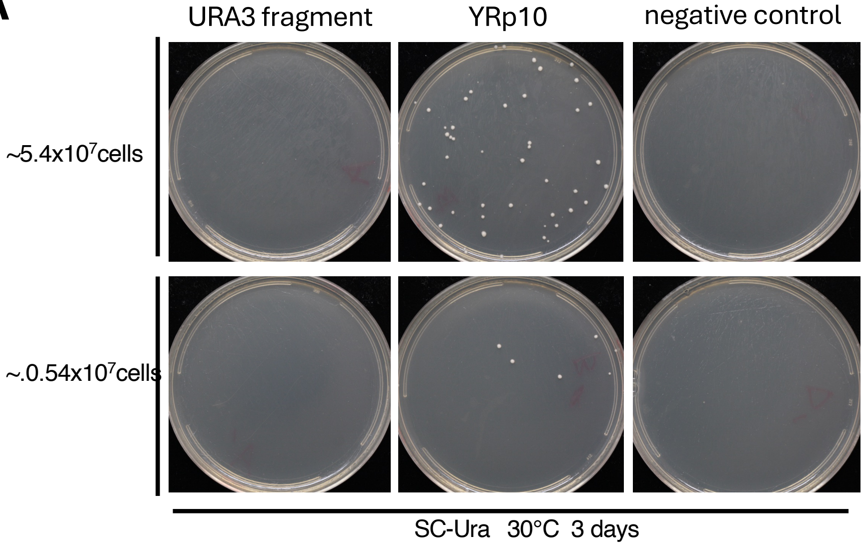


**B**

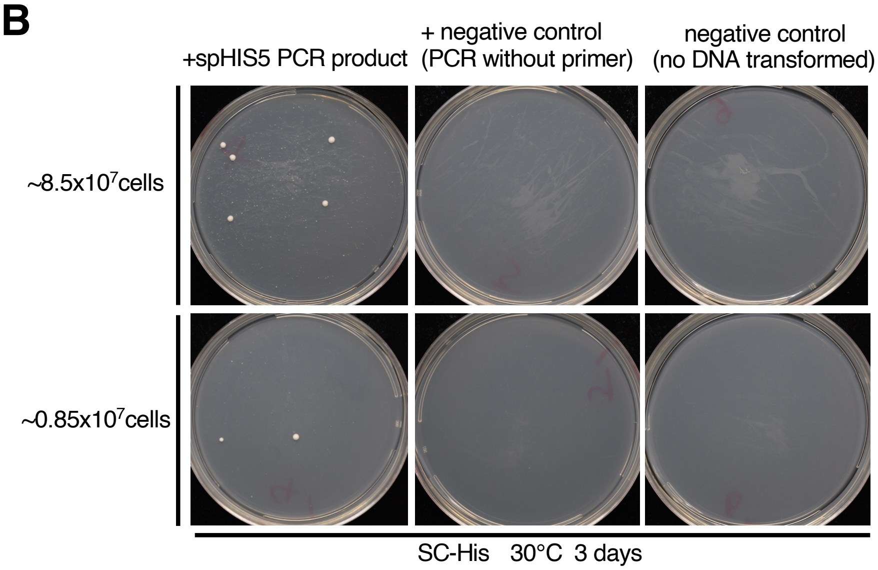


**C**

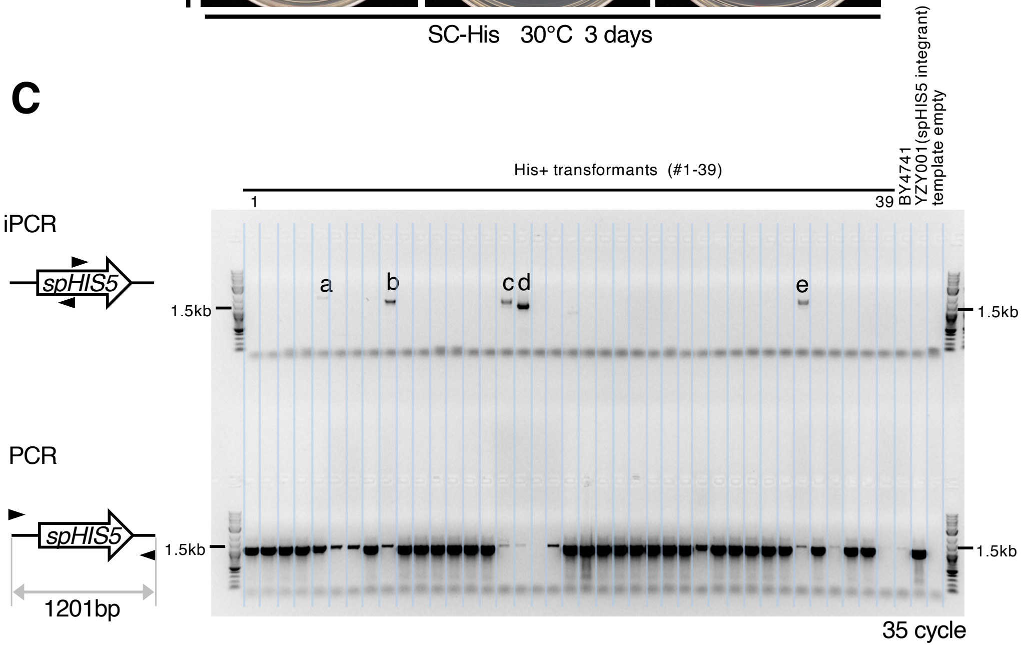


**D**

| iPCR | Junction sequence | spHIS5 fragment end loss |
| --- | --- | --- |
| a | CEN/ARS (647bp) | 117bp loss at 3’end |
| b | $C_{1-3}A$ repeat (376bp) | 71bp loss at 5’end |
| c | $C_{1-3}A$ repeat (474bp) | 84bp loss at 5’end |
| d | $C_{1-3}A$ repeat (162bp) | 89bp loss at 5’end<br>17bp loss at 3’end |
| e | $C_{1-3}A$ repeat (355bp) | 64bp loss at 5’end |
